# Argonaute 1 regulates *smaug* mRNA and acts with Lingerer to control *bicoid* mRNA during the *Drosophila* maternal-to-zygotic transition

**DOI:** 10.64898/2026.12.24.776691

**Authors:** Zhuyi Wang, Harrison W. Smith, Hua Luo, Xin Li, Samuel G. Salamun, Sichun Lin, John M. McLaughlin, Natalie Y.T. Au, Sachdev S. Sidhu, Trevor F. Moraes, Diana P. Bratu, Stéphane Angers, Julie M. Claycomb, Howard D. Lipshitz, Craig A. Smibert

**Affiliations:** Department of Molecular Genetics, University of Toronto, 661 University Avenue, Toronto, Ontario, Canada M5G 1M1; Department of Biochemistry, University of Toronto, 661 University Avenue, Toronto, Ontario, Canada M5G 1M1; Donnelly Centre for Cellular and Biomolecular Research, University of Toronto, 160 College Street, Toronto, Ontario, Canada M5S 3E1; Department of Biological Sciences, Hunter College, City University of New York, 695 Park Avenue, New York, New York, USA 10065; Program in Molecular, Cellular and Developmental Biology, The Graduate Center, City University of New York, 365 Fifth Avenue, New York, New York, USA 10016; School of Pharmacy, University of Waterloo, 10 Victoria Street South, Kitchener, Ontario, Canada N2G 1C5; Leslie Dan Faculty of Pharmacy, University of Toronto, 144 College Street, Toronto, Ontario, Canada M5S 3M2

**Keywords:** Argonaute 1 (AGO1), microRNA (miRNA), miRNA-induced silencing complex (miRISC), post-transcriptional regulation, mRNA stability, Smaug (SMG), Lingerer (LIG), Ubiquitin Associated Protein 2 (UBAP2), Ubiquitin Associated Protein 2 Like (UBAP2L), Bicoid (BCD), RNA-binding protein (RBP), *Drosophila*, maternal-to-zygotic transition (MZT)

## Abstract

The maternal-to-zygotic transition requires coordinated regulation of maternal mRNA translation and decay. Here, we map the RNA and protein interactions of Argonaute 1, the principal miRNA-associated Argonaute in *Drosophila*, during this transition. Argonaute 1 associates with transcripts from 1,472 genes; these transcripts are longer than non-targets and contain more predicted miRNA-binding sites with greater accessibility and more favourable duplex energies. Argonaute 1-bound transcripts exhibit dynamic translational regulation and undergo zygotic factor-dependent decay. Among these is the mRNA that encodes Smaug, an RNA-binding protein that is a major regulator of maternal mRNAs. We show that Argonaute 1 depletion or *miR-309* cluster deletion stabilizes *smaug* mRNA and prolongs Smaug protein expression. We identify 116 Argonaute 1-associated proteins, including Lingerer, a non-canonical RNA-binding protein that associates with transcripts from 904 genes and shares many Argonaute 1 targets. Both proteins associate with *bicoid* mRNA and jointly regulate its clearance and the temporal profile of Bicoid protein expression. These findings position Argonaute 1 within the post-transcriptional regulatory network that controls the timely clearance of essential developmental regulators during the maternal-to-zygotic transition.

## Introduction

Animal embryogenesis is initially directed by maternal gene products loaded into the egg during oogenesis [1,2]. As development proceeds, control is transferred to the zygotic genome in a process termed the maternal-to-zygotic transition (MZT). During the MZT, a large proportion of maternal mRNAs are cleared, and the zygotic genome becomes transcriptionally active in a process known as zygotic genome activation. The *Drosophila* embryo is a well-established model to study the MZT. In this system, maternal transcripts are degraded in two phases: the early phase depends solely on maternal products, whereas the late phase requires zygotic products and thus begins after zygotic genome activation [1,3].

The MZT, especially its early phase, offers an ideal context for studying post-transcriptional regulation in the absence of transcription. To understand how this regulation shapes gene expression in the early embryo, we have characterized the target transcripts and effects on mRNA translation and stability of several RNA-binding proteins (RBPs) during the MZT. Smaug (SMG) represses the translation and/or induces the degradation of a large number of mRNAs during the early MZT [4,5].

Brain tumor (BRAT) and ORB2 contribute to both early and late phases of maternal mRNA degradation whereas Pumilio (PUM) promotes transcript decay only during the late MZT [6–8]. In contrast to these four negative-regulatory RBPs, Rasputin (RIN) enhances target mRNA translation and stability [9].

microRNAs (miRNAs) are ∼22-nucleotide single-stranded RNA molecules that are capable of inducing transcript decay and translational repression [10,11]. To achieve this function, miRNAs form the miRNA-induced silencing complex (miRISC) with an Argonaute protein (Argonaute 1, or AGO1, in *Drosophila*) [12,13] and within this complex the miRNA guides miRISCs to targets through miRNA-RNA complementarity.

miRNAs regulate transcript stability during the MZT. The *miR-430* family in zebrafish is required for the translational repression and degradation of ∼40% of the cleared transcripts [14,15]. Studies on an analogous zygotic miRNA cluster in *Drosophila*, the *miR-309* cluster, support a more modest role during the *Drosophila* MZT [16]. This suggests that although the *miR-309* cluster produces the most abundantly expressed miRNAs upon zygotic genome activation, some or all of the ∼100 other expressed miRNAs may also play important roles in early *Drosophila* embryos [17].

To begin to assess AGO1’s role during the *Drosophila* MZT, we immunoprecipitated (IPed) endogenous AGO1 from 0-2 h and 2-4 h embryo lysates, respectively representing the early and late phases (i.e., before and after zygotic genome activation) of the MZT, and identified co-purifying transcripts by next-generation sequencing. We found that AGO1 binds to transcripts from 1,472 genes during the MZT. Consistent with the known functions of miRISC, AGO1 targets tend to be unstable, are dynamically regulated at the translational level, harbour more and better predicted matches for expressed miRNAs, and are enriched for transcripts bound by the miRISC effector protein Gawky (GW, the fly ortholog of the mammalian TNRC6 proteins [18,19]). The enrichment of miRNA binding sites in AGO1 targets results from the fact that these transcripts are longer than non-targets, a feature our analysis suggests is shared with the targets of AGOs in other organisms.

These experiments identified *smg* mRNA as an AGO1 target. SMG expression is known to be tightly regulated. The mRNA is translationally repressed during oogenesis and its translation is turned on during a process known as egg activation, which in flies is typically coincident with fertilization [4,20,21]. Activation of *smg* translation requires the Pan Gu (PNG) kinase and results in the accumulation of SMG protein during the MZT. Both *smg* mRNA and protein are then degraded at the end of the MZT through mechanisms that require new transcription [4,7,22–24]. Here we show that the temporal expression profile of *smg* mRNA and protein requires both AGO1 and the *miR-309* cluster.

We also profiled AGO1’s protein interactors during the MZT by performing IP-mass spectrometry (IP-MS) and identified 116 AGO1-interacting proteins, including factors involved in miRNA function, cytoskeletal and membrane dynamics, post-transcriptional regulation, and translation. Among the interactors, we focused on Lingerer (LIG), a non-canonical RBP whose human homologs are UBAP2 and UBAP2L. We IPed an endogenously expressed LIG-GFP fusion protein, identified LIG-bound transcripts from 904 genes and found that these RNAs overlap extensively with those bound by AGO1. One such target mRNA encodes the essential transcription factor Bicoid (BCD). We show that *bcd* mRNA and protein expression are regulated by both AGO1 and LIG.

## Materials and methods

### Drosophila stocks

All stocks were cultivated under standard laboratory conditions of 25°C and 65% humidity on a cornmeal-, yeast- and molasses-based food. The following *Drosophila* stocks were used: the *miR-309* cluster deletion mutant was *miR-309-6^Δ1^/CyO* [*16]* (RRID: BDSC_58922), the Gal4 driver line was *P[mat-tub-Gal4]mat67*; *P[mat-tub-Gal4]mat15* [25], the line where the endogenous *lig* gene was tagged with GFP was *PBac[EGFP-IV]lig[KM0657]* (RRID: DGRC_109992), the *AGO1* shRNA line was *P[TRiP.HMS00610]attP2* (formerly RRID: BDSC_33727), the mCherry shRNA line was *P[VALIUM20-mCherry.RNAi]attP2* (RRID: BDSC_35785), the *lig* shRNA line was *P[TRiP.HMJ23346]attP40* (RRID: BDSC_61857), the lexA shRNA line on the second chromosome was *P[TRiP.HMS05772]attP40* (RRID: BDSC_67947), the lexA shRNA line on the third chromosome was *P[TRiP.HMS05775]attP2* (RRID: BDSC_67946). Wild-type flies were *w^1118^*. Wild-type embryo lysates for immunoprecipitation were collected from a large-scale culture that was established using *w^1118^* flies.

For the experiments related to *smg*, *AGO1*-knockdown embryos were collected from *P[mat-tub-Gal4]mat67/+*; *P[mat-tub-Gal4]mat15/+* virgins that had been mated to *P[TRiP.HMS00610]attP2* homozygous males. Control-knockdown embryos were collected from virgins of the same genotype mated to *P[VALIUM20-mCherry.RNAi]attP2* homozygous males. Embryos lacking miRNAs from the *miR-309* cluster were collected from *miR-309-6^Δ1^/miR-309-*6^Δ1^ virgins mated to *miR-309-6^Δ1^/miR-309-*6^Δ1^ males. For the experiments related to *bcd*, embryos were collected from *P[mat-tub-Gal4]mat67/P[TRiP.HMJ23346]attP40*; *P[mat-tub-Gal4]mat15/+* or *P[mat-tub-Gal4]mat67/P[TRiP.HMS05772]attP40*; *P[mat-tub-Gal4]mat15/+* virgins that had been mated to *P[TRiP.HMS00610]attP2* or *P[TRiP.HMS05775]attP2* homozygous males.

### Synthetic antibody purification

GW IPs employed the anti-GW Fab D021 [26] and the C1 Fab [27] as a negative control. Both Fabs were purified from *E. coli* as previously described [27]. DNA encoding the anti-AGO1 Fab, R006 [26], was inserted into a vector to enable expression of a single-chain IgG (scIgG) version. The control scIgG, 4275 [28], which recognizes *Gaussia* luciferase, served as a negative control. These plasmids were purified from *E. coli* using a MaxiPrep column (Thermo Fisher Scientific). Thirty-three µg of each plasmid was diluted in 5 mL of Freestyle media (Thermo Fisher Scientific Inc) and sterilized by filtering through a Steriflip (Millipore Sigma), after which 165 µL of the transfection agent (PEI MAX, Polysciences) was added. This mixture was then added to a 50 mL culture of Freestyle 293-F cells (Thermo Fisher Scientific) at a density of 8×10^6^ cells/mL with viability of at least 90%. Cells were grown for 7 days at 37°C, 5% CO2, at 100 rpm. On day 7, cells were pelleted by centrifugation at 4°C, 3000 × *g* for 10 minutes. The supernatant containing the secreted antibody was added to a gravity column with 5 mL Protein A beads, washed 5× with PBS, eluted with 0.1 M glycine (pH 2), and neutralized immediately with 1 M Tris (pH 10) buffer.

### Immunoprecipitations

Embryos were collected and aged on yeasted apple juice agar plates for the indicated time intervals at 25°C, dechorionated with ice-cold bleach (4% sodium hypochlorite) for 2 minutes, washed with 0.1% Triton X-100, and crushed in lysis buffer (∼2 mL/g of embryos) consisting of 150 mM KCl, 30 mM HEPES-KOH (pH 7.4), 1 mM MgCl2 and supplemented with 1 mM DTT, and protease inhibitors (1 mM AEBSF, 2 mM benzamidine, 2 µg/mL pepstatin A, 2 µg/mL leupeptin). Extracts for AGO1 IPs were supplemented with phosphatase inhibitors (10 mM β-glycerophosphate, 1 mM sodium pyrophosphate, 5 mM sodium fluoride, 1 mM sodium orthovanadate). Trehalose was added to a final concentration of 250 mM for AGO1 IP-RT-qPCR and western blots or 500 mM for IP-MS and IP-western. The lysate was then cleared by centrifugation at 4°C, 21,000 × g for 15 minutes, and the supernatant was collected for immediate use or stored at -80°C.

GW IPs used the anti-GW Fab and the C1 Fab described above and were carried out as previously described [6]. LIG IPs followed the same protocol, except that they used 40 µL of Protein G beads and either 20 µg of anti-GFP IgG (Millipore Sigma, G6539) or purified mouse IgG (Millipore Sigma, I5381).

Extracts for AGO1 IPs were diluted to a final protein concentration of 3 mg/mL for experiments to identify bound RNAs, or 10 mg/mL for IP-MS experiments, with lysis buffer including the supplements indicated above and Triton X-100 added to a final concentration of 0.1%, after which the diluted lysate was centrifuged at 4°C and 21,000 × *g* for 15 minutes. Where indicated, RNase A was added to a final concentration of 0.35 µg/µL. The resulting supernatant was applied to 45 µL of protein A beads that carried 45 µg of either anti-AGO1 or 4275 scIgGs. These IPs were mixed end-over-end for 3 hours at 4°C and, after extensive washing with lysis buffer plus supplements, they were processed as described below for RNA-seq, RT-qPCR, western blot, or mass spectrometry.

### RNA extraction

Total RNA was extracted using the TRI Reagent (BioShop Canada Inc., Cat #TR118) following the manufacturer’s protocol with minor modifications. For extraction from whole embryos, 10-15 µL of embryos were homogenized in 200 µL TRI reagent, and lysates were centrifuged at 4°C, 21,000 × *g* for 15 minutes. For RNA extraction after IP, beads were incubated with 300 µL TRI reagent at room temperature for 10 minutes. In both cases, the aqueous phase was extracted twice with chloroform, followed by overnight isopropanol precipitation (with glycogen for IPed samples, and no glycogen for total RNA) at -20°C. Pellets were washed 3 × 15 minutes with 75% ethanol and resuspended in nuclease-free water.

### Reverse transcription - quantitative real-time polymerase chain reaction (RT-qPCR)

For RNA extracted from embryos, 1 µg of total RNA was treated with 1 unit of DNase I (ThermoFisher) in a total volume of 10 µL for 15 minutes at room temperature, according to the manufacturer’s instructions. Then, 1 µL of 25 mM EDTA was added to the mixture, after which it was incubated at 65°C for 10 minutes. cDNA synthesis was performed using 5.5 µL of the above reaction containing 500 ng of total RNA or 10% of the RNA extracted from the beads used in IPs with Superscript IV reverse transcriptase (Invitrogen) using random hexamer primers for total RNA or gene-specific primers for miRNAs, where the latter were designed as previously described [29]. The resulting cDNAs were diluted 1:25 using RNase-free water, and 5 µL of this diluted sample was combined with 5.5 µL of 2× SensiFAST SYBR (Meridian Biosciences #BIO-98050) and 0.25 µL of 10 µM of each PCR primer. The reactions were run on a CFX384 Real-Time System (Bio-Rad) and the resulting data were analyzed using the comparative Ct (2^-ΔΔCt^) method [30]. Primer sequences are listed in Supplementary Tables S1 and S2.

### Western blots

The following primary antibodies were used: mouse anti-AGO1 (1:1000) from Drs. Haruhiko and Mikiko Siomi [31], rat anti-GW (1:1000) [32], guinea pig anti-SMG (1:10,000) [4], rat anti-BCD (1:1000) from Dr. Paul Macdonald, and rabbit anti-LIG (1:100) from Dr. Lei Zhang [33]. Loading controls were visualized with mouse anti-Actin (1:10,000, Sigma, Cat #A4700) or guinea pig anti-DP1 (1:2,000) [34].

For IP-westerns, IPs were performed as described above for AGO1 IP-MS except in a smaller volume (350 µL of 10 mg/mL lysate with 15 µg of scIgG), and protein was eluted by boiling for 3 minutes in 25 µL of 2× SDS-PAGE sample buffer after which 3.5 µL was resolved via SDS-PAGE on 6% or 8% gels. For whole-embryo lysates, 20 µg of total protein was loaded.

Gels were transferred to PVDF membranes at 100 V for 50 minutes in the presence of 0.05% SDS in Tris-Glycine buffer. The blot was blocked at room temperature with 1% non-fat milk in PBST (PBS with 0.1% Tween-20) for 2 hours and then incubated with primary antibodies (in 1% non-fat milk in PBST) at 4°C overnight. Blots were then washed 3 × 10 minutes with PBST at room temperature and incubated with the appropriate HRP-conjugated secondary antibodies (1:5,000, Jackson ImmunoResearch) in 1% non-fat milk in PBST at room temperature for 1 hour. The blot was washed 3 × 10 minutes with PBST and developed using Immobilon Luminata Crescendo Western HRP substrate (Millipore, Cat #WBLUR0500). Blots were imaged using a Bio-Rad Chemidoc MP Universal Hood III imager, and band intensities were quantified using ImageJ [35].

### Mass spectrometry and interactor identification

IPs for MS were performed as described above after which they were washed two times with lysis buffer plus supplements containing no Triton X-100, transferred to a fresh tube, then washed twice more in lysis buffer minus Triton X-100. Beads were then incubated in 2 µg trypsin (Pierce^TM^ Trypsin Protease, MS Grade) in 200 µL of 50 mM ammonium bicarbonate overnight with end-over-end rotation at room temperature. The digested peptides were collected, and a second elution with 200 µL of 50 mM ammonium bicarbonate was performed at room temperature for 30 minutes. The two fractions were pooled, flash-frozen in liquid nitrogen, and dehydrated in a rotary evaporator overnight. Chromatography and mass spectrometry were then performed as previously described [8].

ProHits software [36] was used to perform SAINT analysis to identify AGO1-interacting proteins [37]. Proteins were filtered through the Trans-Proteomic Pipeline [38] for an iProphet probability > 0.95 and a number of unique peptides ≥ 2. SAINT was used to determine the probability of interaction for each identified prey protein (selected options: number of compressed controls = 3, burn-in period, nburn = 2000; iterations, niter = 5000, lowMode = 1; minFold = 1; normalize = 1; nCompressBaits = 3). AGO1-interacting proteins were defined as those with an AvgP score (‘SAINT score’) ≥ 0.9 and a Bayesian false discovery rate (BFDR) ≤ 0.05.

### RNA-seq

Samples subjected to RNA-seq were depleted of abundant non-coding RNAs (rRNAs, 7S RNA) as previously described [39]. Libraries were constructed with the NEBNext Ultra II Directional RNA Library Prep Kit and employed random primers to initiate cDNA synthesis according to the manufacturer’s instructions. Sequencing was performed on Illumina NovaSeq 6000 at the Next Generation Sequencing Facility, The Centre for Applied Genomics (TCAG), The Hospital for Sick Children, Toronto, ON, Canada.

Adaptor sequences were trimmed using default settings of TrimGalore-0.6.7 [40], a wrapper around Cutadapt v2.10 [41]. Next, rRNA sequences documented by SILVA were removed with SortMeRNA-4.3.6 [42,43], with parameters set to “--fastx --out2 --paired_out --match 3 --mismatch -10 --gap_open 15 --gap_ext 5”. The remaining reads were then aligned to the *Drosophila* genome (FlyBase v6.58 [44]) with STAR-2.7.10b, with the following settings “--outSAMtype BAM Unsorted --outReadsUnmapped Fastx --sjdbGTFfile ./dmel-all-r6.58.gtf --outSAMprimaryFlag AllBestScore --outFilterType BySJout --twopassMode Basic” [45]. The resulting bam files were shuffled with the ‘samtools bamshuf’ command [46] before quantification with Salmon-1.9.0, with parameters set as “--validateMappings --writeUnmappedNames --numGibbsSamples 30 --gcBias --useEM --mimicBT2” [47]. Each GW RIP sample had two technical replicates, whose reads were combined during the alignment step by providing all four files to one STAR command.

To identify RNAs that were significantly enriched in AGO1, GW or LIG IPs, we used the R package DESeq2 v1.42.1 in R-4.3.3 [48]. Then, quantified reads from Salmon outputs were collapsed into gene-level information, where genes containing transcripts with the same sequences were also collapsed into one. After filtering for expressed genes that reached the cutoff of TPM > 1 in at least 3 out of 9 samples, raw counts were then normalized using DESeq2 and used for statistical analyses. For AGO1 RNA-seq results, target genes were those > 2-fold enriched in AGO1 IP over control IP with Benjamini-Hochberg-adjusted *P* < 0.05. For GW and LIG RNA-seq results, target genes were those > 1.5-fold enriched in target IP over control IP with Benjamini-Hochberg-adjusted *P* < 0.05.

### GO term enrichment analysis

The Gene Ontology (GO) term enrichment analysis was performed using gProfiler2 v0.2.3 [49] in R, using genes detected in input samples as the user-specified background.

### Target RNA length of Argonaute proteins and other RBPs

The lists of RNAs bound and unbound by various Argonaute proteins [50–53] and five other RBPs, including SMG [5], PUM [39], BRAT [6], RIN [9] and ORB2 [8] for sequence length were obtained from the indicated publications.

*Drosophila* gene names were mapped to FlyBase v6.58 [44], while mouse and human gene names and gene IDs were mapped to GRCm39 [54] and GRCh38 [55], respectively. PUM targets were characterized at the transcript isoform level and therefore directly analyzed, whereas the longest isoform was chosen for each gene for other datasets.

### miRNA binding site prediction

For miRNA-binding-site predictions, we first filtered all miRNAs previously detected in 0-4 h embryos for those strands that account for more than 20% of the total reads from a locus [17], which we defined as “guide strands”. Only 6-mer seeds (nucleotides 2-7, inclusive) from guide strands were included in analyses. We selected the longest isoform of each gene and, in the case of a tie, the isoform with the longest 3′ UTR was chosen. We then searched for perfect seed matches (excluding GU base pairs) for all expressed seeds and calculated their accessibility with the MFRA (Motif and Flanking Region Accessibility) pipeline [56], which uses RNA secondary structure predictions made with the RNAplfold function within the ViennaRNA-2.5.1 package [57]. Then, for each seed-RNA predicted match, the maximum accessibility score was selected, and an average was calculated for each gene over all seeds.

For every miRNA-gene pair, we also used RNAhybrid-2.1.2 [57,58] to predict the binding sites using the full miRNA sequence (not allowing GU base pairs within the 6-mer seed region) on the longest transcript isoform. Then, the maximum -ΔG was calculated for each miRNA-RNA pair, and an average was calculated for each gene across all miRNAs.

Only sites predicted by both MFRA and RNAhybrid were analyzed. When comparing number of predicted seed matches between AGO1 targets and non-targets, the longest isoform of all expressed genes was included. When comparing seed match accessibility and -ΔG of predicted miRNA binding sites, transcripts lacking predicted matches/sites were excluded. Because more non-target transcripts harbour no sites, the comparison is more conservative than including all transcripts.

When predicting miRNA binding sites on *smg* 3′ UTR with RNAhybrid, at most 1 GU pair is allowed in the 6-mer seed region to reduce false negatives.

### Compare target overlaps between sets

For each comparison, we considered only genes that were expressed in both datasets. For the AGO1, LIG and other RBP datasets, expressed genes were defined as those detected in the corresponding input samples.

When AGO1 and LIG targets were compared with the Thomsen et al. 2010 dataset [22], expressed genes were defined as the union of genes assigned to any of the five classes in their analysis.

When AGO1 and LIG targets were compared with the Kronja et al., 2014 dataset [59], the background was defined as expressed mRNAs in activated eggs (Table S1 of Kronja et al., 2014) [59].

### RNA kinetics and translational efficiency of AGO1 targets

To assess the expression level of transcripts in wild-type embryos, we reprocessed previous raw RNA-seq data [60] from 0-5 h embryos using the pipeline described above. Next, we retained genes expressed at ≥ 0.2 TPM in 0-0.5 h embryos so that RNA levels at subsequent time points could be reliably normalized to those at the initial time point. TE analysis employed previously published data [61].

## Results

### AGO1 binds to transcripts from 1,472 target genes in the early *Drosophila* embryo

To analyze AGO1’s scope of action during the MZT, we IPed endogenous AGO1 and identified co-purifying transcripts by RNA-sequencing (RNA-seq). Zygotic transcription increases the overall levels of miRNAs in the embryo [17]; we, therefore, chose two time points for our experiments, 0-2 h and 2-4 h, to capture targets before and after zygotic genome activation, respectively. To IP AGO1, we made use of a synthetic Fab that we previously generated against the AGO1 PAZ domain (Fig. 1a and [26]). Here, we converted this Fab into a single-chain IgG (scIgG) and confirmed that it IPs AGO1 and its partner binding protein GW, as well as select miRNAs (Fig. 1b-c).

**Figure 1.**
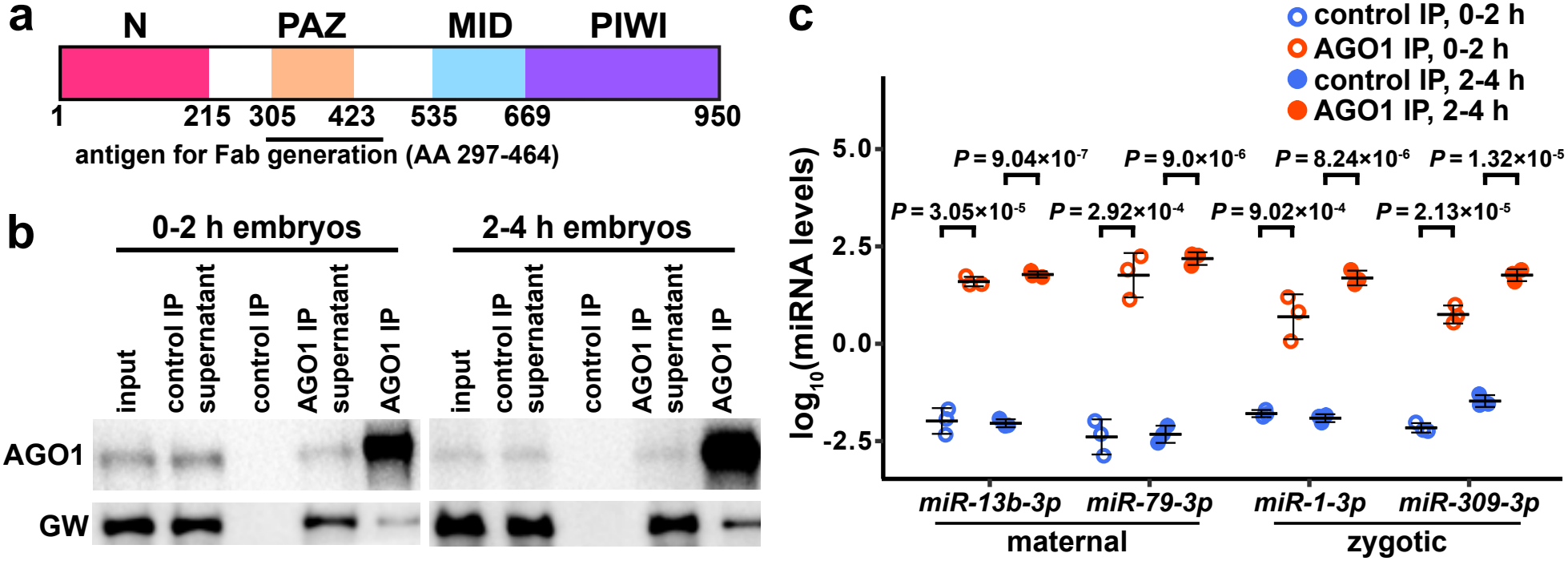
GW and miRNAs co-IP with AGO1. (**a**) Domain architecture of AGO1. The region previously used as the antigen to select AGO1-specific Fabs [26] is indicated. Amino acid positions refer to the AGO1-PB protein isoform. (**b**) Western blot analysis of AGO1 and GW in IPs prepared from 0-2 h or 2-4 h embryo extracts using the AGO1-specific scIgG or an scIgG directed against an unrelated negative-control protein, *Gaussia* luciferase. (**c**) RT-qPCR quantification of the indicated maternally deposited and zygotically expressed miRNAs in IPs using the same antibodies as in b. n = 3, error bars represent standard deviation and one-sided Student’s *t*-test *P* values are indicated.

Co-purifying RNAs, together with inputs, were subjected to depletion of rRNAs and 7S RNA [39] after which cDNA libraries were constructed using random primers and sequenced at an average depth of 32.6 million reads per sample. We then used DESeq2 [48] to define AGO1 targets as those > 2-fold enriched with adjusted *P* < 0.05 in AGO1 IP compared to control IPs using an irrelevant scIgG. Using these criteria, transcripts from 894 out of 4,704 expressed genes were identified as AGO1 targets in 0-2 h embryos, and 1,260 out of 5,390 expressed genes in 2-4 h embryos (Fig. 2a-b).

**Figure 2.**
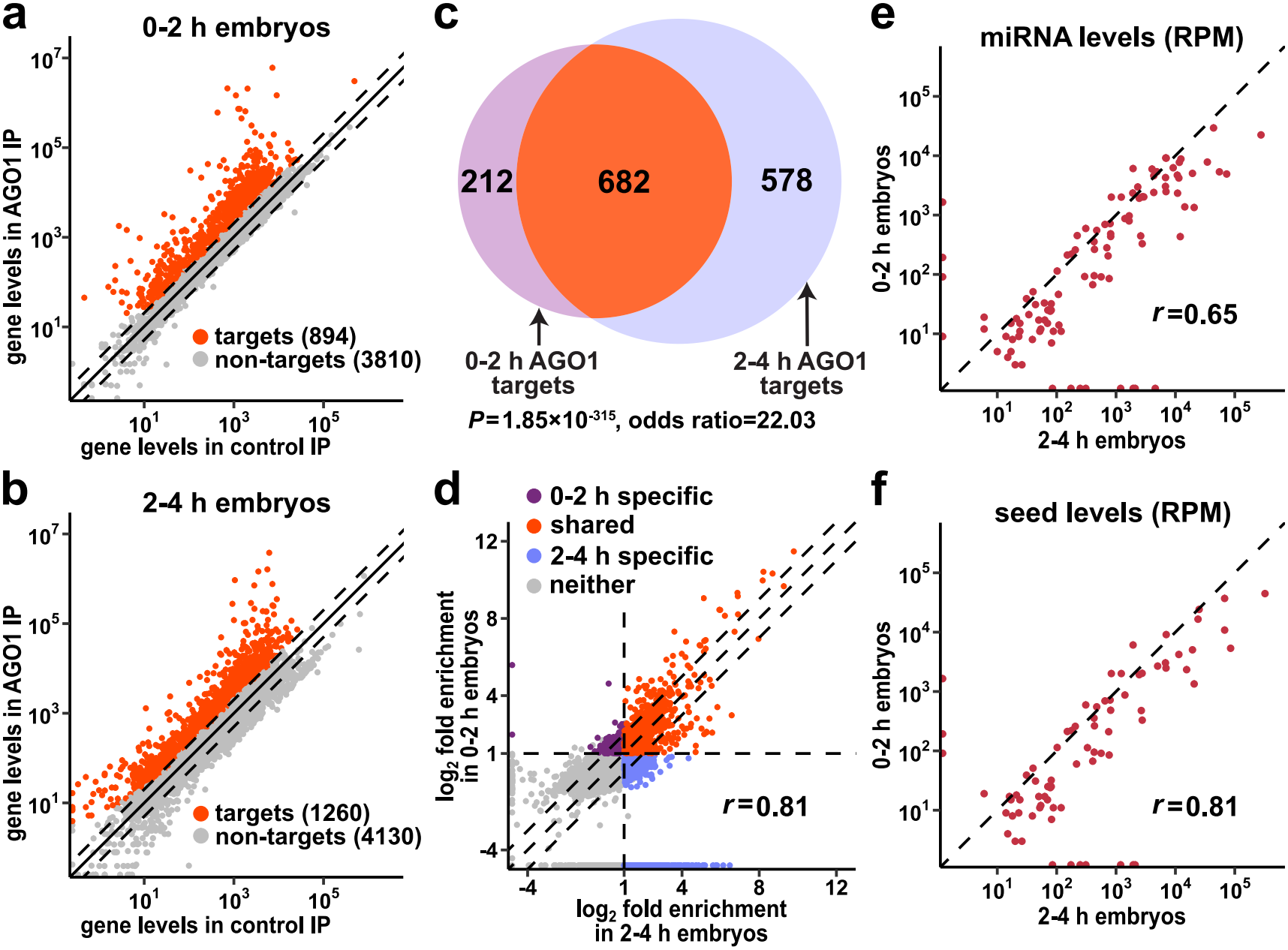
AGO1 interacts with the transcripts from 1,472 genes during the MZT. (**a** and **b**) Scatterplots comparing the abundance of each transcript in AGO1 IPs and negative-control IPs prepared from 0-2 h (**a**) or 2-4 h (**b**) embryos. AGO1 targets (red dots) were defined as enriched > 2-fold in AGO1 IPs relative to control IPs, with a Benjamini-Hochberg-adjusted *P* value < 0.05. n = 3. (**c**) Venn diagram showing the overlap between AGO1 target transcripts identified at 0-2 h and 2-4 h, among the 5,430 genes expressed in either stage. The Fisher’s exact test *P* value and odds ratio for the overlap are indicated. (**d**) Comparison of transcript enrichment in AGO1 IPs at 0-2 h (y-axis) and 2-4 h (x-axis) for all 5,430 genes expressed in either stage, with the Pearson correlation coefficient (*r*) indicated. Red dots denote transcripts identified as AGO1 targets at both time points (682 genes); purple and blue dots denote targets identified exclusively at 0-2 h (212 genes) or 2-4 h (578 genes), respectively; grey dots denote non-targets at both time points (3,958 genes). (**e** and **f**) Previously published miRNA expression data [17] were used to compare guide-strand expression levels (e; 103 miRNAs) and their corresponding 6-mer seed sequence levels (f; 77 unique seeds) in 0-2 h and 2-4 h embryos, with the Pearson correlation coefficients (*r*) indicated. Each dot represents one miRNA (**e**) or one seed sequence (**f**).

Target transcripts from the two time points overlapped significantly (*P* = 1.85×10⁻³¹⁵, odds ratio = 22.03; Fig. 2c), and fold enrichments in AGO1 versus control IPs were strongly correlated across all genes (Pearson’s *r* = 0.81; Fig. 2d). Of the 578 2-4 h-specific targets, 314 did not meet our expression cutoff in 0-2 h embryos, suggesting that they are zygotically transcribed. Removing these genes left 264, of which 45% showed similar fold enrichments (i.e., differing by less than two-fold) in AGO1 versus control IPs at the two time points, as did 68% of 0-2 h-specific targets. Thus, many apparently stage-specific targets do not meet the fold-enrichment or *P* cutoffs used to score targets at the other time point. Together, these data indicate that AGO1 binds largely the same transcripts in 0-2 h and 2-4 h embryos, and that many apparent differences reflect zygotic expression or scoring cutoffs rather than distinct target sets.

Because miRNAs guide AGO1 to its targets, we asked whether similar miRNA profiles at the two time points could account for the large overlap in bound transcripts. To test this, we compared miRNA expression in 0-2 h and 2-4 h embryos using previously published data [17]. For miRNAs that account for more than 20% of the reads from their locus (hereafter ’guide strands’), expression levels at the two time points were correlated (Pearson’s *r* = 0.65; Fig. 2e), and most (77/103) increased between 0-2 h and 2-4 h. Because the seed (defined here as nucleotides 2-7) is a major determinant of miRNA-target binding [62], we also combined guide strands that share the same seed. The 103 guide strands represent 77 unique seeds, whose levels were more strongly correlated between the two time points (Pearson’s *r* = 0.81; Fig. 2f); again, most (59/77) increased at 2-4 h. These results suggest that the large overlap in AGO1 targets at the two time points reflects a similar complement of miRNAs and seeds.

The increase in target number at 2-4 h likely reflects both the appearance of zygotically transcribed targets (described above) and the increases in AGO1 protein and miRNA levels [17]. Given the overall similarity of targets between the two time points, we treated all AGO1 targets as a single set for further analyses.

### AGO1 targets harbour more and better predicted miRNA sites

Given the importance of the miRNA seed in target RNA binding [62], AGO1 targets are expected to be enriched for sequences complementary to expressed seeds. Thus, we searched AGO1 targets for the 77 seeds from expressed guide strands that we defined above. We analyzed the sequence of full transcripts, as well as the 5′ UTRs, open reading frames (ORFs) and 3′ UTRs separately, as an AGO1-CLIP study of *Drosophila* tissue culture cells detected miRNA-binding sites in 5′ UTRs, ORFs, and 3′ UTRs at a ratio of approximately 1:5.5:4 [50].

As shown in Figure 3a and b, AGO1 targets on average harboured more seed matches than non-targets when considering either the full-length transcripts or only 3′ UTRs, respectively; the same held true for 5′ UTRs and ORFs (Supplementary Fig. S1a-b). Additional features are known to contribute to miRNA-RNA interactions. For example, single-stranded sequences in an RNA represent better quality miRNA binding sites [63]. In addition, higher-affinity interactions between miRNAs and their targets can improve binding-site quality [64,65]. We therefore calculated the average site accessibility [56,57] and the average -ΔG of miRNA-RNA duplexes [57,58]. As expected, miRNA sites in AGO1 targets were predicted to be more accessible and have more favourable predicted duplex energies than those on non-targets when considering full-length transcripts as well as individually analyzing 5′ UTRs, ORFs and 3′ UTRs (Fig. 3c-f and Supplementary Fig. S1c-f).

**Figure 3.**
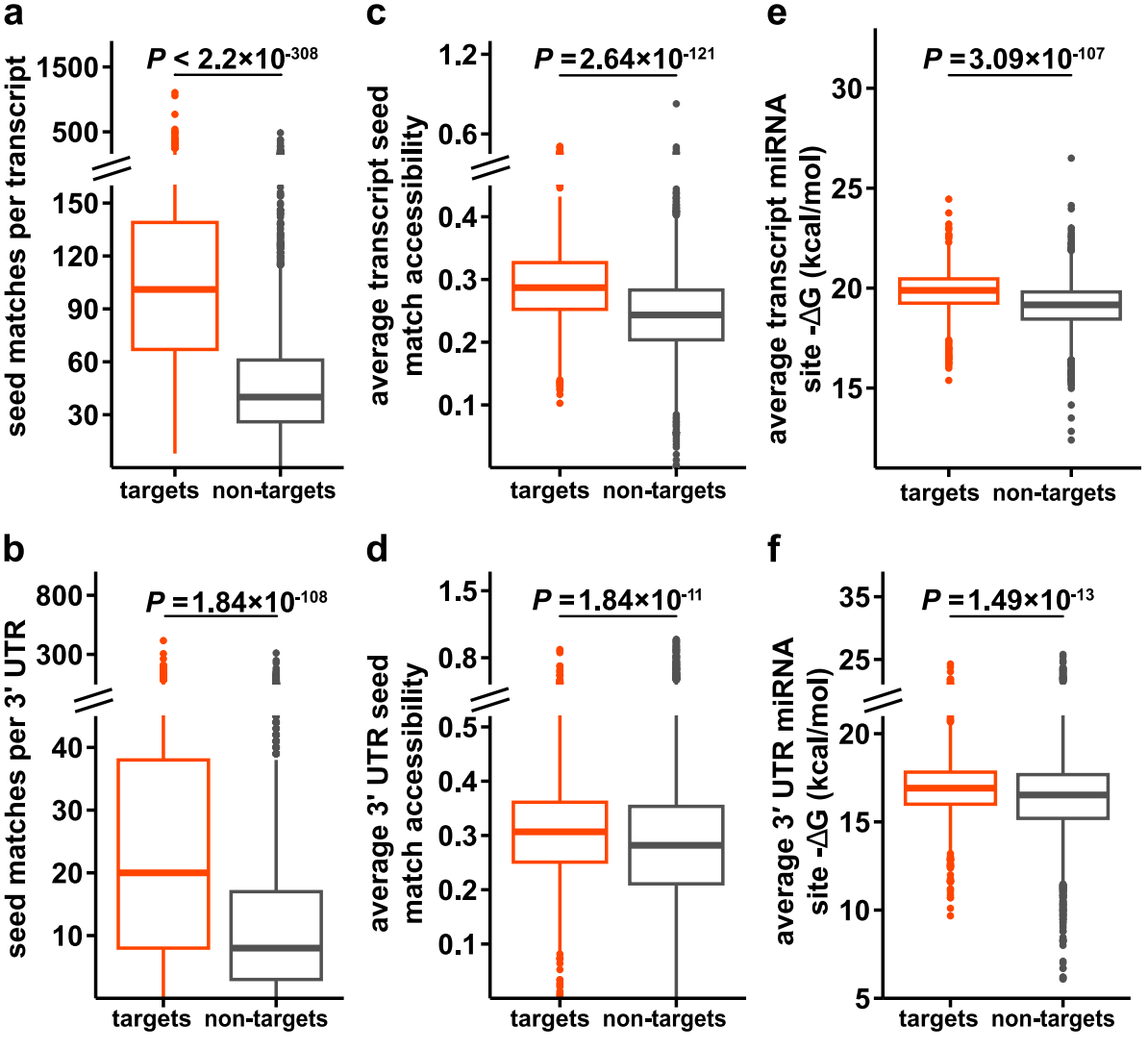
AGO1 targets harbour more and better-predicted miRNA-binding sites. (**a** and **b**) Distribution of predicted miRNA seed-match sites per full-length transcript (**a**) and per 3′ UTR (**b**). (**c** and **d**) Average predicted accessibility of seed-match sites within full-length transcripts (**c**) and within 3′ UTRs (**d**). (**e** and **f**) Average predicted binding-site free energy (-ΔG) for miRNA-RNA duplexes in full-length transcripts (**e**) and 3′ UTRs (**f**). Each feature—number of seed matches per transcript, average seed match accessibility, and average -ΔG—was calculated separately for full transcripts and 3′ UTRs (displayed here), as well as ORFs, and 5′ UTRs (Supplementary Fig. S1). As such, the indicated two-sided Wilcoxon rank-sum test *P* values were Bonferroni corrected for four comparisons.

The fact that target transcripts have more seed matches than non-targets prompted us to explore the role that transcript length might play in this difference. Target transcripts and their 5′ UTRs, ORFs, and 3′ UTRs were all significantly longer than the corresponding regions in non-targets (Fig. 4a, and Supplementary Fig. S2). In addition, analysis of published datasets showed the same trend for *Drosophila* AGO1 in tissue culture cells [50], mouse AGO2 in early T cells [51] and human AGO2 in K-562 cells [52,53] (Fig. 4b-d).

**Figure 4.**
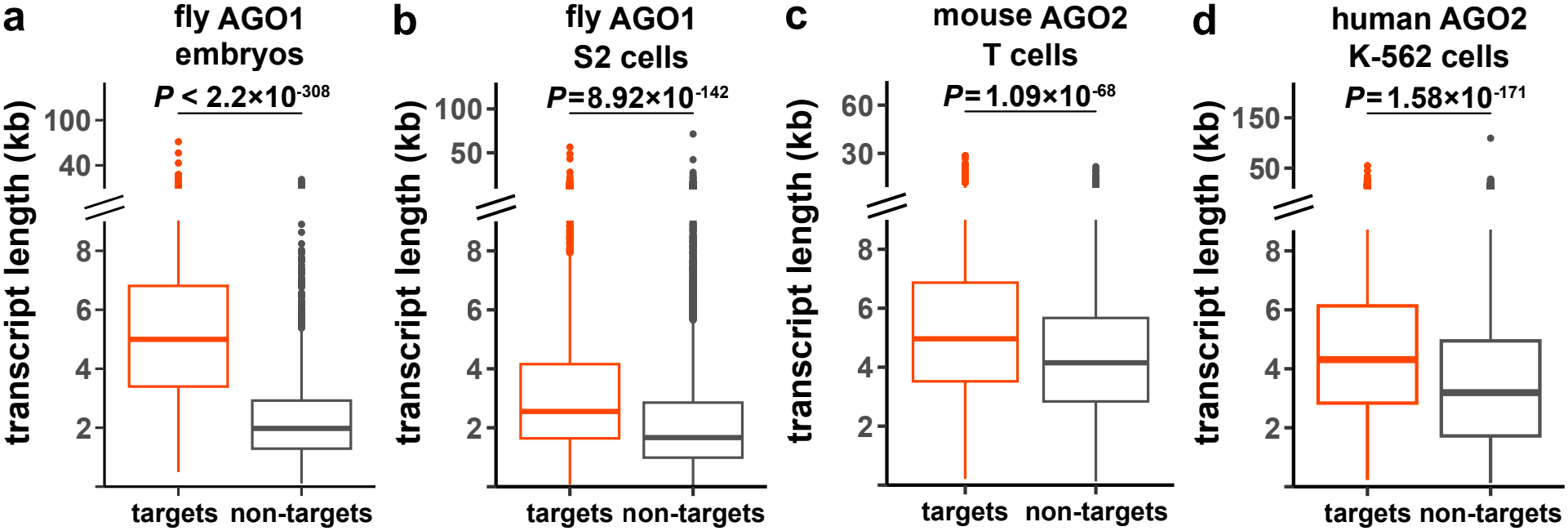
AGO target transcripts tend to be longer than non-targets. Transcript lengths of AGO targets and non-targets are compared for *Drosophila* AGO1 in early embryos (**a**; this study), *Drosophila* AGO1 in S2 cells (**b**; [50]), mouse AGO2 in T cells (**c**; [51]), and human AGO2 in K-562 cells (**d**; [52,53]). Two-sided Wilcoxon rank-sum test *P* values that were Bonferroni corrected for four comparisons are indicated.

Finally, we compared the number of seed matches in targets versus non-targets after length normalization and found that targets and non-targets did not differ in the number of seed matches per kilobase (kb) when we considered full transcripts, 5′ UTRs or ORFs (Supplementary Fig. S3a-c).

However, the 3′ UTRs of targets had statistically significantly more seeds than non-targets per kb, but the actual difference was subtle (median was 22.16 seed matches/kb for targets versus 21.56/kb for non-targets) (Supplementary Fig. S3d).

Together, these data suggest that the targets of AGO1 are longer than non-targets, and carry more seed-complementary sites that are predicted to be more accessible and have higher affinities for their corresponding miRNAs.

### AGO1 targets are unstable and translationally regulated

miRISC triggers mRNA decay and/or translational repression [10,11]; thus, we used a previously published dataset [60] to compare the transcript levels of targets and co-expressed non-targets in wild-type embryos over the first 4.5 hours of embryogenesis, a period spanning the MZT. Both AGO1 targets and non-targets displayed similar expression profiles, with large decreases in transcript levels between 2-2.5 h and 3-3.5 h (Fig. 5a and Supplementary Fig. S4a), suggesting a wave of degradation requiring zygotic factors. Although AGO1 targets showed slightly higher percentages of RNA remaining than non-targets at 3-3.5 h and 4-4.5 h (Supplementary Fig. S4a), this difference was driven by the upper tail of the distribution, likely reflecting zygotic transcription of a subset of AGO1 targets.

**Figure 5.**
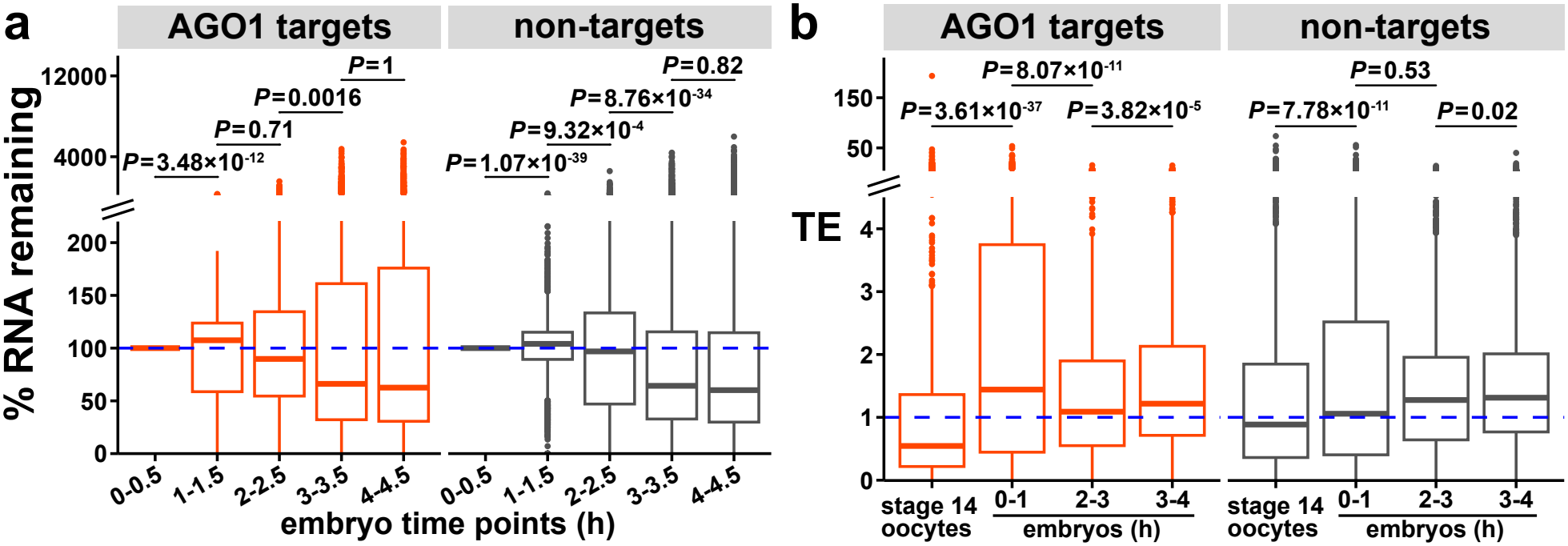
AGO1 target transcripts are destabilized and translationally regulated. (**a**) RNA-seq data [60] were used to compare changes in the abundance of AGO1-bound target transcripts and non-target transcripts during the first 4.5 h of embryogenesis. The percentage of RNA remaining, where levels in 0-0.5 h embryos were set to 100%, across the time course is shown separately for AGO1 targets and non-targets. Comparisons of RNA abundance between targets and non-targets at individual developmental time points are shown in Supplementary Fig. S4a. (**b**) TEs of AGO1 targets and non-targets in stage 14 oocytes and during the first 4 h of embryogenesis were separately compared using published data [61]. Comparisons of TEs between targets and non-targets at each developmental stage are provided in Supplementary Fig. S4b. Two-sided Wilcoxon rank-sum test *P* values are indicated that were Bonferroni corrected for twelve comparisons (eight in Fig. 5a and four in Supplementary Fig. S4a) and ten comparisons (six in Fig. 5b and four in Supplementary Fig. S4b).

A role for AGO1 in zygotic decay is supported using data from an earlier analysis where the authors divided transcripts into five kinetic categories [22]: Class I RNAs are stable, Class II RNAs require maternal factors for decay, Class III RNAs are degraded by maternal factors and then accumulate again upon zygotic genome activation, Class IV RNAs require zygotic factors for decay, and Class V RNAs require both maternal and zygotic factors for decay. AGO1 targets were significantly depleted for Class I RNAs (i.e., those that are stable), neither enriched nor depleted for Class II, III and V RNAs but were significantly enriched for Class IV RNAs (*P* = 5.9×10^-11^, odds ratio = 1.9, Supplementary Table S4), consistent with a role for AGO1 in a decay pathway that requires zygotic factors.

To assess mRNA translation, we used published ribosome profiling data [61], which outputs a translational efficiency (TE) value for each mRNA. The TEs of non-targets tended to increase from stage 14 oocytes, the final stage of oogenesis, to the end of the MZT (Fig. 5b and Supplementary Fig. S4b). In contrast, AGO1 targets had substantially lower TEs than non-targets in stage 14 oocytes and underwent a large increase in TEs in 0-1 h embryos (Fig. 5b and Supplementary Fig. S4b). At later time points, target-RNA TEs decreased at 2-3 h, and then rose at 3-4 h to levels comparable to those of non-targets at that time point. We conclude that translational regulation of AGO1 targets is more dynamic than and distinct from non-targets during early development.

### The targets of AGO1 overlap significantly with transcripts bound by BRAT and ORB2

As described in the Introduction, we have previously characterized the targets and functions of several RBPs during the *Drosophila* MZT. Four of these proteins, SMG, PUM, BRAT, and ORB2, repress the translation and/or promote the degradation of target RNAs, whereas RIN enhances target mRNA translation and stability [4–6,8,9,39]. Because individual mRNAs can be regulated by multiple trans-acting factors, we asked whether AGO1 might act together with these RBPs on a transcriptome-wide scale to control maternal RNA expression. As a first step, we compared AGO1 targets with those of each RBP (Supplementary Table S5). We found that RIN and PUM target RNAs were depleted of AGO1 targets (*P* ≤ 1.3×10^-4^, odds ratio ≤ 0.48), SMG targets were neither enriched nor depleted (*P* = 0.55, odds ratio = 0.72), while the targets of BRAT and ORB2 were enriched (*P* ≤ 0.0022, odds ratio ≥ 1.4). Interestingly, these data are consistent with the length preferences of these factors, where RIN and PUM prefer shorter targets, SMG displays no length preference, while AGO1, BRAT and ORB2 prefer longer transcripts (Supplementary Fig. S5).

The significant overlap of BRAT and ORB2 target RNAs with AGO1 targets prompted us to do pairwise comparisons of the levels of the various subgroups of transcripts during the MZT (i.e., bound only by AGO1, bound only by BRAT or ORB2, and co-bound by AGO1+BRAT or AGO1+ORB2; Supplementary Figs. S6 and S7). Strikingly, targets of BRAT or ORB2 alone, as well as those shared with AGO1, showed substantial decreases in levels by 2-2.5 h, whereas transcripts bound only by AGO1 decreased substantially only at 3-3.5 h. The delay in the AGO1 only bound group is consistent with a requirement for zygotic factors in AGO1-associated decay, suggested above. Whether AGO1 contributes to the degradation of co-bound RNAs during the third and fourth hours of embryogenesis cannot be determined from these analyses.

We next compared the TEs of mRNAs bound by AGO1, BRAT or ORB2 alone or in combination. As noted above, AGO1 targets have low TEs in stage 14 oocytes but show a marked increase in TE in 0-1 h embryos (Fig. 5b), and this pattern persisted when BRAT or ORB2 targets were excluded (Supplementary Figs. S6 and S7). In stage 14 oocytes, AGO1+BRAT co-bound mRNAs had lower TEs than mRNAs bound by BRAT alone but did not differ significantly from those bound by AGO1 alone. AGO1+ORB2 co-bound mRNAs had lower TEs than mRNAs bound by either AGO1 or ORB2 alone. In all cases, mRNAs bound by none of AGO1, BRAT or ORB2 had higher stage 14 TEs than any of the bound groups.

The change in TE between stage 14 oocytes and 0-1 h embryos also depended on the combination of bound factors. mRNAs bound only by BRAT showed no increase in TE, whereas AGO1+BRAT co-bound mRNAs showed an increase. mRNAs bound only by ORB2 showed a decrease in TE, whereas AGO1+ORB2 co-bound mRNAs had similar TEs in the two stages. These findings suggest that the translational behaviour of target mRNAs is associated with the combination of regulatory proteins bound to them. Again, we note that although binding was defined in embryos rather than oocytes, embryonic binding status was nonetheless informative about the distinct TE trajectories of these groups.

### AGO1 targets are enriched for genes that encode proteins involved in transcriptional regulation, the cytoskeleton, and signaling

To gain insight into the processes that AGO1 might regulate during the MZT, we performed Gene Ontology (GO) analysis with gProfiler2 [49]. Four enriched terms stood out. The first is “regulation of transcription by RNA polymerase II” (*P* = 5.03×10^-18^, odds ratio = 2.38). This list includes genes that encode DNA-binding transcription factors and proteins with direct, established roles in transcriptional or chromatin regulation. This suggests an indirect role for AGO1 in shaping the transcriptome in the early embryo by controlling the expression of these genes.

Another enriched term is “cytoskeleton organization” (*P* = 2.96×10^-9^, odds ratio = 1.96). Genes falling into this category include those encoding proteins involved in the function of microtubules, centrosomes, spindle poles, and the kinetochore, all of which play central roles in the rapid mitotic divisions that occur during the MZT. AGO1 regulation of such factors might relate to the nuclear division defects reported for embryos laid by *AGO1* heterozygous mothers [66]. Other genes in the “cytoskeleton organization” GO term encode proteins involved in actin regulation, Rho family signaling and intracellular transport, which could suggest a role in embryo cellularization, during which the plasma membrane invaginates between the blastoderm nuclei to generate a cellular epithelium.

Other enriched terms include “canonical Wnt signaling pathway” (*P* = 2.84×10^-4^, odds ratio = 2.71) and “Notch signaling pathway” (*P* = 9.74×10^-4^, odds ratio = 2.63). Both pathways are active during the first four hours of embryogenesis [67,68]. Both pathways are subject to miRISC regulation in other developmental contexts [69,70] and these data suggest that both could also be miRNA regulated in the early *Drosophila* embryo.

### AGO1 and GW share RNA targets

Because GW is a well-characterized interactor of AGO1 that mediates miRISC repression [18,19], we next identified the RNAs that co-purify with GW using our anti-GW Fab that was selected to bind a portion of the protein’s Q-rich region ([26], Fig. 6a). IPs were performed using 0-3 h embryo extracts, and co-purifying RNAs were sequenced as described above. This approach identified the RNAs from 97 genes as GW targets (fold enrichment > 1.5, adjusted *P* < 0.05, in GW IPs versus control IPs with an irrelevant Fab) (Fig. 6b). There was a significant overlap between AGO1-bound and GW-bound RNAs (*P* = 1.23**×**10^-37^, odds ratio = 19.65, Fig. 6c). The targets shared between GW and AGO1 exhibited significantly higher fold enrichments in AGO1 IPs compared to AGO1-bound RNAs that did not co-purify with GW (*P* = 2.43**×**10^-10^, Fig. 6d). Moreover, the 14 transcripts classified as GW-specific showed higher AGO1-IP enrichment, as a group, than transcripts classified as targets of neither protein (P=0.012, Fig. 6d), suggesting that some may also associate with AGO1 but fall below our target-calling thresholds. The smaller number of targets identified in GW IPs may reflect differences in IP efficiency between our anti-GW Fab and anti-AGO1 scIgG, and/or less efficient recovery of RNAs whose association with GW is mediated indirectly through AGO1.

**Figure 6.**
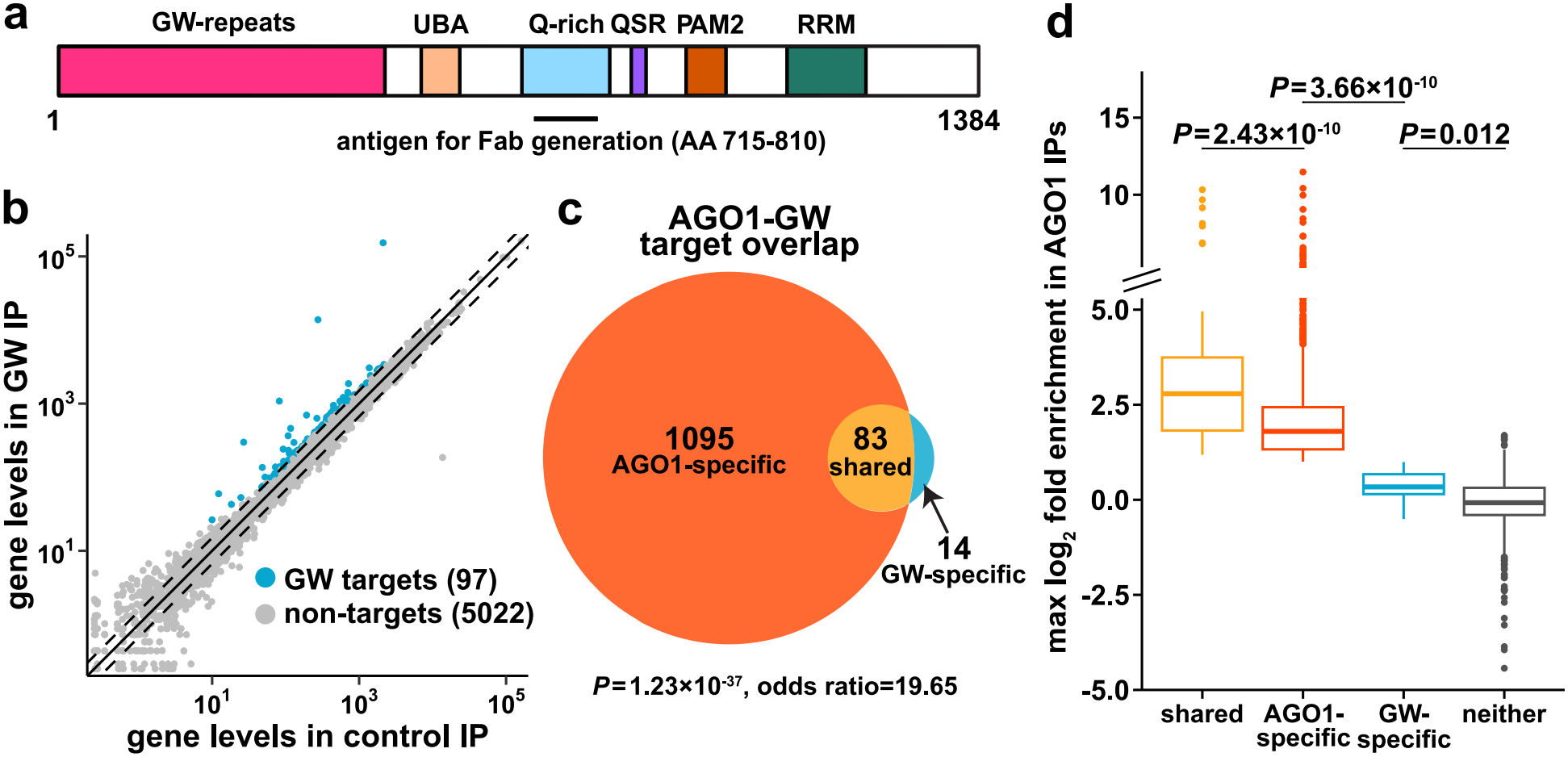
GW-bound transcripts substantially overlap AGO1 target transcripts. (**a**) Domain architecture of GW. The region previously used as the antigen to select GW-specific Fabs [26] is indicated. Amino acid positions refer to the PA protein isoform. (**b**) Scatterplot comparing the abundance of each transcript in GW IPs and negative-control IPs from 0-3 h embryos. GW targets (blue) were defined as transcripts enriched by more than 1.5-fold in GW IPs relative to control IPs, with a Benjamini-Hochberg-adjusted *P* value < 0.05, n = 3. (**c**) Venn diagram showing the overlap between GW-bound and AGO1-bound transcripts in early embryos. The Fisher’s exact test *P* value and odds ratio for the overlap are indicated. Comparisons between AGO1 and GW were restricted to the 4,822 genes expressed in both datasets, as defined by detection in the corresponding input samples; 3,630 of these were bound by neither protein. (**d**) Maximum AGO1-IP enrichment versus control IPs, measured across the 0-2 h and 2-4 h embryo samples, for transcripts bound by both AGO1 and GW, AGO1 alone, GW alone, or neither protein. Gene numbers in each category are as in c (shared, AGO1-only and GW-only) and the 3,630 genes bound by neither protein. Two-sided Wilcoxon rank-sum test *P* values that were Bonferroni corrected for three comparisons are indicated.

### AGO1 and the *miR-309* cluster miRNAs are required to clear *smg* mRNA during the MZT

We next focused on the *smg* mRNA as an AGO1 target. SMG is an RBP that represses the translation and induces the degradation of hundreds to thousands of mRNAs early in the MZT [4,5]. Our data indicated that AGO1 is bound to *smg* mRNA in both 0-2 and 2-4 h embryos (fold enrichment in AGO1 IP versus control IP ≥ 2.48, *P* ≤ 1.24×10^-35^) and we, therefore, tested whether AGO1 participates in the regulation of *smg* mRNA and protein expression. We knocked down *AGO1* by crossing males that express a short hairpin RNA (shRNA) against *AGO1* under the control of a UAS-regulated promoter to females expressing a maternally contributed Gal4 activator protein. The embryos resulting from this cross contain high levels of the Gal4 activator, which turns on transcription of the UAS-shRNA construct when new transcription initiates at ∼2.5 h into embryogenesis. The control in this experiment employed males carrying a UAS shRNA transgene against the mCherry fluorescent protein. Western blot analysis indicated that AGO1 levels in control embryos increased during the MZT as previously reported [17] (Supplementary Fig. S8). In AGO1-knockdown embryos, AGO1 protein levels were reduced at 3-4 h (i.e., after the onset of zygotic transcription) (Supplementary Fig. S8).

SMG protein is present in early embryos within a narrow time window. Maternally deposited *smg* mRNA is translated upon egg activation [4,20,21,71] leading to SMG protein being present during the first three hours of embryogenesis, after which SMG protein is targeted for clearance by the SCF E3-ligase [23,24]. Degradation of *smg* mRNA begins between the second and third hours of embryogenesis through a mechanism that requires BRAT and PUM with defects in *smg* mRNA degradation resulting in ectopic SMG protein expression [7]. The profiles of *smg* mRNA and protein expression in mCherry-knockdown embryos (Fig. 7) were similar to those previously described in wild-type embryos [7,23,24,71]. In contrast, *smg* mRNA was stabilized in *AGO1*-knockdown embryos and ectopic SMG protein was observed in 3-4 h embryos (Fig. 7).

**Figure 7.**
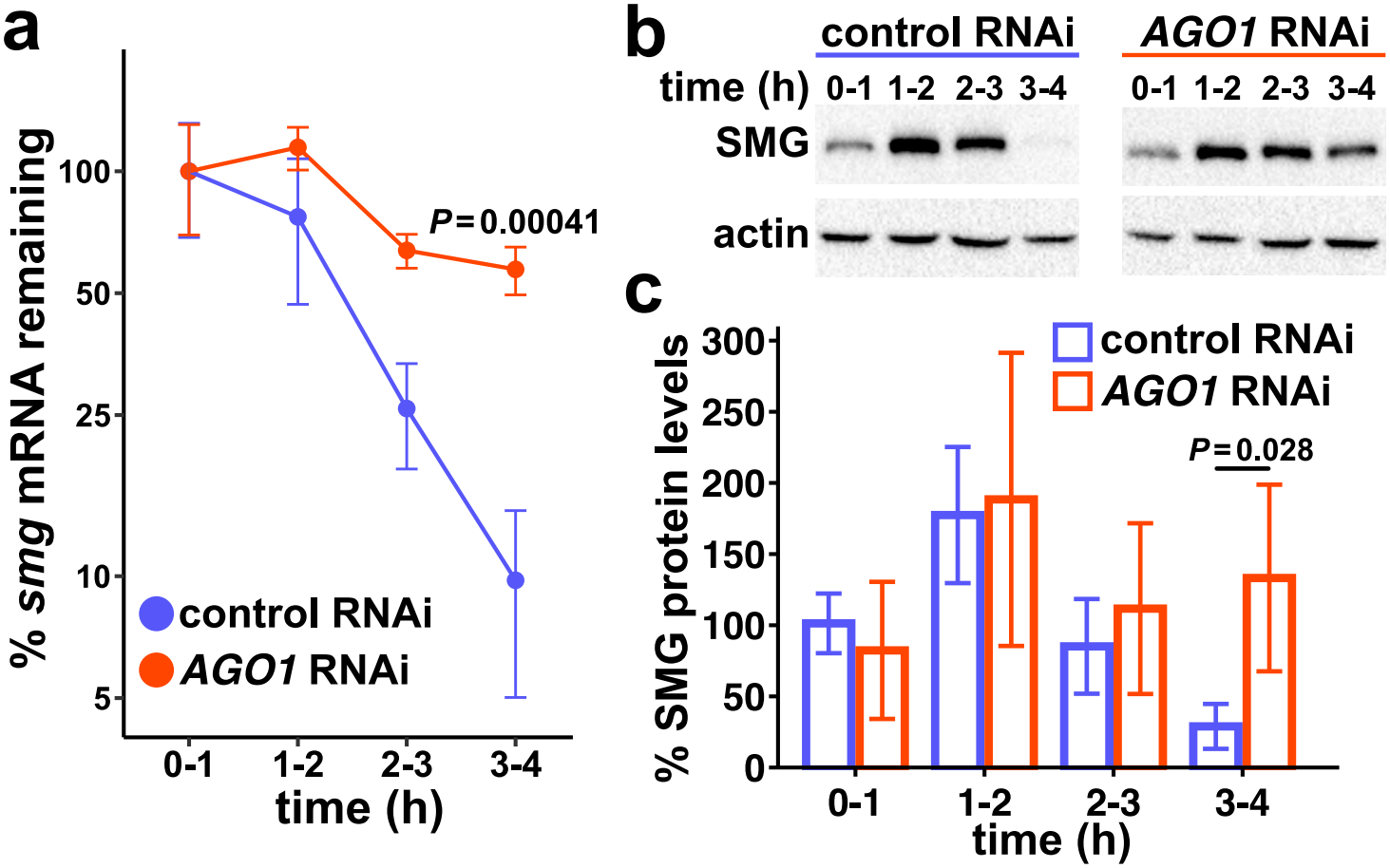
AGO1 regulates *smg* during the MZT. Total RNA and protein were isolated from embryos expressing an shRNA against *AGO1* or a control shRNA targeting mCherry, at the indicated time intervals. (**a**) *smg* mRNA abundance was quantified by RT-qPCR and normalized to *RpL32* mRNA. Values are expressed relative to the mean value in 0-1 h embryos, which was set to 100%. (**b**) Representative immunoblots showing SMG and actin protein levels. (**c**) Quantification of SMG protein abundance from immunoblots, expressed as a percentage of the actin loading control (i.e., SMG signal/actin signal × 100). For a and c, n = 3, error bars represent standard deviation and one-sided Student’s *t*-test *P* values are indicated.

The degradation of *smg* mRNA is driven largely by its 3′ UTR [7]. We, therefore, identified miRNAs that could recognize the *smg* 3′ UTR using RNAhybrid [58] to predict potential binding sites of all expressed miRNAs [17], considering both the seed region and additional 3′ complementarity (Supplementary Table S3). Two of the miRNAs identified in these analyses, *miR-286* and *miR-4*, are predicted to bind to an overlapping site in the *smg* 3′ UTR (Fig. 8a). They are encoded by the *miR-309* cluster, from which some of the most highly expressed miRNAs are transcribed after zygotic genome activation [17]. We assessed *smg* mRNA and SMG protein levels in wild-type embryos and embryos carrying a deletion of the *miR-309* cluster [16] by RT-qPCR and western blotting, respectively. Upon loss of the *miR-309* cluster, *smg* mRNA was stabilized with higher levels in 3-4 h mutant embryos (Fig. 8b). Concomitant with *smg* mRNA stabilization, we also detected ectopic SMG protein in 3-4 h embryos (Fig. 8c-d). Taken together, these data support a model in which AGO1 and the *miR-309* cluster miRNAs regulate *smg* mRNA expression with failure to do so resulting in ectopic SMG protein expression. We note that the stabilization of *smg* mRNA in AGO1-knockdown embryos was more dramatic than what we saw in the *miR-309* cluster deletion mutant, suggesting that other miRNAs might also target the *smg* mRNA.

**Figure 8.**
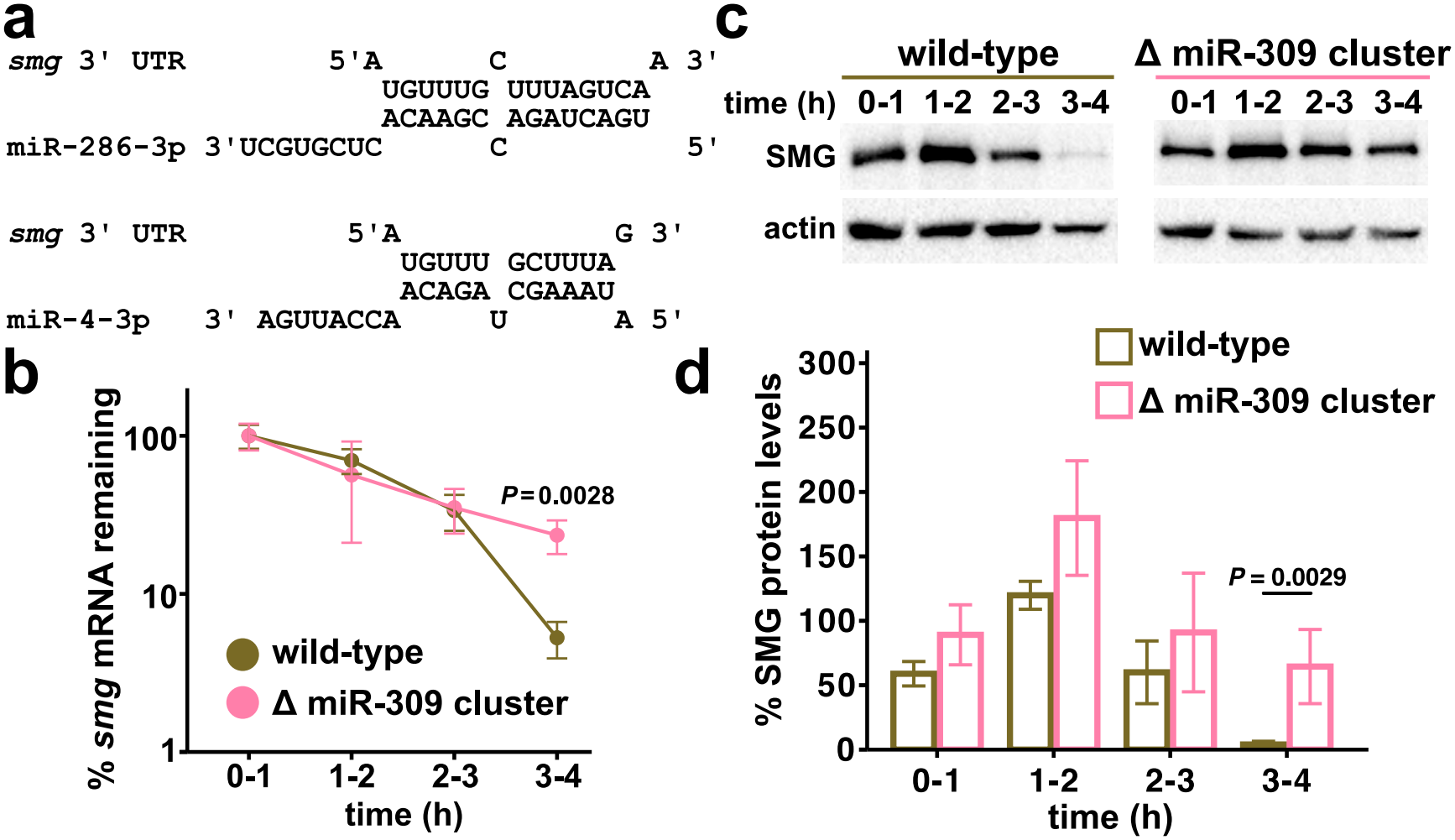
The *miR-309* cluster of miRNAs regulates *smg* during the MZT. (**a**) Predicted partial duplexes between the *smg* 3′ UTR and the *miR-309* cluster miRNAs *miR-286-3p* and *miR-4-3p*. (**b**-**d**) Total RNA and protein were isolated from wild-type and *miR-309* cluster deletion mutant embryos collected at the indicated time intervals. (**b**) *smg* mRNA abundance was quantified by RT-qPCR and normalized to *RpL32* mRNA. Values are expressed relative to the mean value in 0-1 h embryos, which was set to 100%. (**c**) Representative immunoblots showing SMG and actin protein levels. (**d**) Quantification of SMG protein abundance from immunoblots, expressed as a percentage of the actin loading control (i.e., SMG signal/actin signal × 100). For b and d, n = 3, error bars represent standard deviation and one-sided Student’s *t*-test *P* values are indicated.

### AGO1 interacts with 116 proteins in early *Drosophila* embryos

We next characterized AGO1’s protein partners via IP-MS. To identify RNA-dependent and RNA-independent protein interactors, we IPed AGO1 from 0-2 and 2-4 h embryos, in the presence or absence of excess RNase A using the same scIgGs described above. Interactors were identified using Significance Analysis of INTeractome (SAINT) analysis [36,37]. Out of 116 interactors (Fig. 9), 33 were detected only in the absence of RNase A, suggesting their interactions were RNA-dependent.

**Figure 9.**
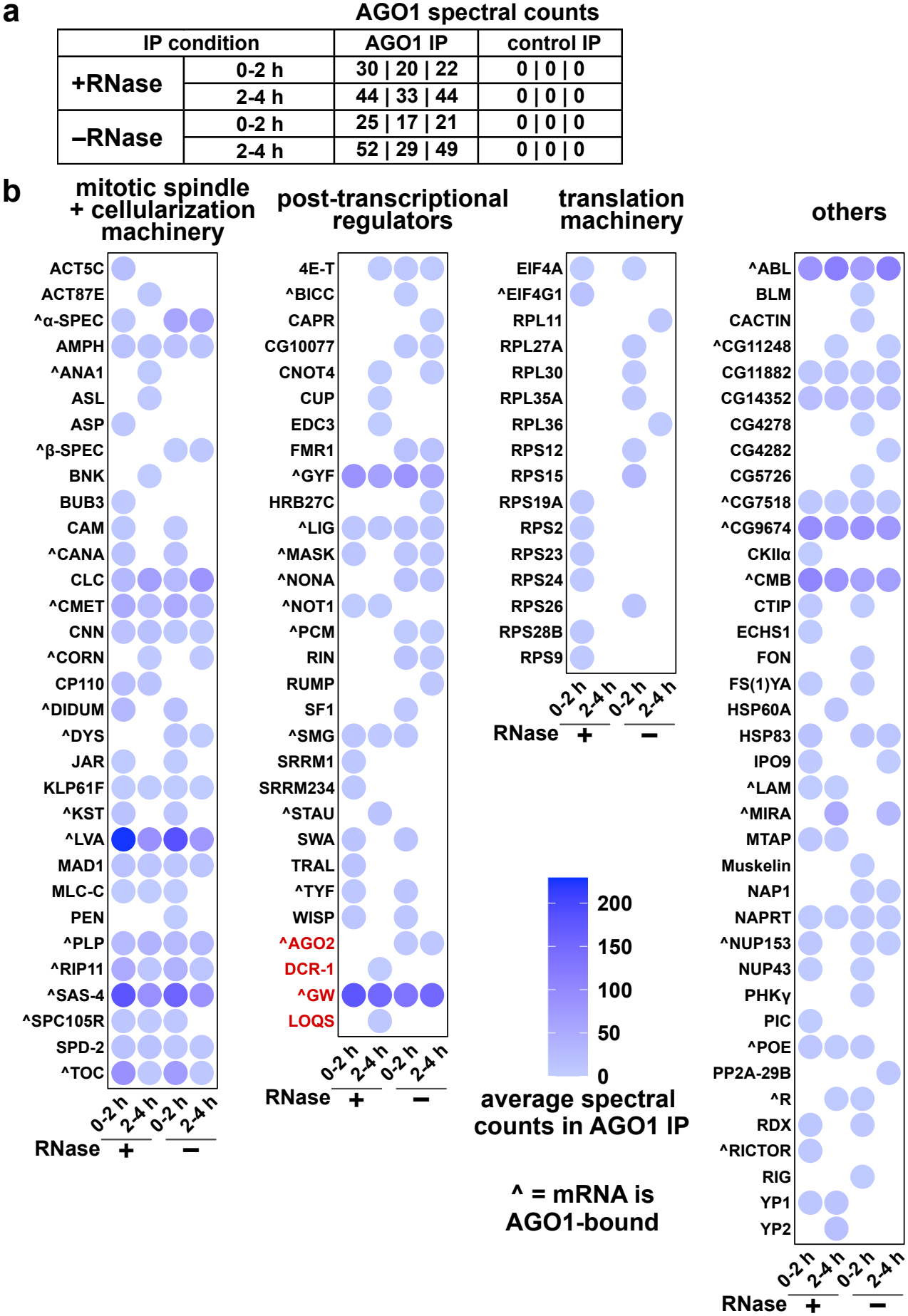
AGO1 interacts with 116 proteins during the MZT. (**a**) Extracts from 0-2 h and 2-4 h embryos were subjected to IP with the anti-AGO1 scIgG or a negative-control scIgG, in the presence or absence of RNase A. IPs were analyzed by MS and the resulting AGO1 spectral counts for each IP condition from three biological replicates are indicated. (**b**) Shown are proteins scored by SAINT as significant AGO1 interactors in at least one of the four AGO1-IP conditions, with mean spectral counts (three biological replicates) indicated only for the conditions in which they were scored as significant. Proteins were assigned to one of four functional categories (mitotic spindle and cellularization machinery, post-transcriptional regulation, translation, or other) on the basis of annotated or predicted functions. Filled circles represent spectral counts in AGO1 IPs, with darker blue indicating higher counts. Columns correspond to the 0-2 h and 2-4 h embryo samples prepared with (+RNase) or without (−RNase) RNase A. Proteins labelled in red are components of the small RNA machinery, while proteins marked with a caret (^) are encoded by transcripts identified as AGO1-bound.

Among the remaining 83 RNA-independent interactors, 31 were detected at both time points, whereas 52 were detected at only one, suggesting these interactions may be temporally regulated.

This list of interactors included small RNA pathway components, AGO2, GW, DCR-1 and LOQS, as well as components of the CCR4-NOT deadenylase complex (NOT1 and CNOT4), which is known to function in miRISC-mediated repression [18,19]. Our AGO1 interactome also included 24 RBPs and other post-transcriptional regulators, among them FMR1 and SMG, which were previously shown to co-purify with AGO1 [72,73]. These included eight with established roles in translational repression and/or mRNA decay (4E-T, BICC, CUP, EDC3, GYF, PCM, SMG and TRAL), three that promote target mRNA stability and/or translation (RIN, TYF and WISP), and three that can either activate or repress translation depending on the target RNA (CAPR, FMR1 and HRB27C). Three others are known to contribute to subcellular RNA localization (RUMP, SWA and STAU). We also recovered components of the translation-initiation machinery, including eIF4A (through which AGO1 can repress target translation [74]) and eIF4G1, together with 14 ribosomal proteins—nine small-subunit and five large-subunit proteins.

Members of two unanticipated protein groups were identified in the IP-MS data, namely the mitotic spindle apparatus and the cortical-membrane/cellularization machinery. Proteins in the first group included ones associated with (1) the centriole (ANA1, ASL, CP110 and SAS-4), (2) the centrosome (CNN, PLP, and SPD-2), (3) the mitotic spindle (ASP, DYS, KLP61F, PEN and TOC) and (4) the kinetochore (BUB3, CANA, CMET, SPC105R and MAD1). Proteins associated with the cortical-membrane/cellularization machinery included: (1) components of the actomyosin network (ACT5C/87E, BNK, α-SPEC, β-SPEC, KST, and MLC-C), (2) proteins involved in actin-based movement (DIDUM, JAR and CAM) and (3) proteins involved in membrane dynamics (AMPH, CLC, CORN, LVA, and RIP11).

We next compared the list of AGO1-interacting proteins to the list of AGO1-bound mRNAs. For this analysis, we considered only proteins whose mRNAs were expressed in our AGO1 RNA-seq data, and we found that for 39 of 93 their mRNAs were bound by AGO1 (Fisher’s exact test P = 0.002, odds ratio 2.0). This significant enrichment was confined to RNA-independent interactions (33/68, Fisher’s exact *P* = 1.61×10^-4^, odds ratio = 2.57 compared to 6/25 RNA-dependent interactions, Fisher’s exact *P* = 0.83, odds ratio 0.85). Association of AGO1 with specific proteins as well as the mRNAs that encode them suggests that AGO1 functions in a post-transcriptional regulatory network that regulates the expression of proteins with which it interacts.

### LIG binds to transcripts from 904 genes during the MZT

Next, we focused on the functional significance of the RNA-independent AGO1-LIG co-purification observed in our IP-MS data. LIG was identified as an RBP because it co-purifies with polyadenylated RNA in proteome-wide screens [75,76]. Like many proteins identified in such screens, LIG lacks a well-characterized RNA-binding domain [77] and is thus classified as a non-canonical RBP. The specific roles of most of these proteins in RNA metabolism remain unknown [78].

As a first step, we profiled the RNA targets of LIG genome-wide, using an anti-GFP antibody to IP an endogenously tagged LIG-GFP fusion protein from 0-3 h embryos. Sequencing, at an average depth of 37.8 million reads per sample, identified the RNAs from 904 genes as LIG-bound (fold change > 1.5, adjusted *P* < 0.05, compared to IP with purified mouse IgG) (Fig. 10a). LIG-bound transcripts significantly overlapped with those bound by AGO1 (*P* = 3.93×10^-93^, odds ratio = 5.1, Fig. 10b), were depleted for targets of PUM, SMG and BRAT, and were neither enriched nor depleted for targets of ORB2 and RIN (Supplementary Table S6). Consistent with the overlap with AGO1 targets, LIG targets were enriched in zygotically degraded transcripts (Class IV from [22], *P* = 1.1 ×10^-21^, odds ratio = 2.5) while Classes I, II, III and V were either depleted or neither enriched nor depleted (Supplementary Table S7). In addition, LIG-bound RNAs were enriched in several of the same GO terms as AGO1 targets, including “regulation of transcription by RNA polymerase II” (*P* = 3.73×10^-13^, odds ratio = 2.34), “cytoskeleton organization” (*P* = 5.58×10^-5^, odds ratio = 1.77) and “canonical Wnt signaling pathway” (*P* = 7.3×10^-3^, odds ratio = 2.46). Comparison of transcript fold-enrichments in AGO1 IPs versus control IPs to LIG versus control IPs suggests that while some targets are bound by both proteins, others are likely targeted by only one (Fig. 10c). Indeed, after removing non-targets from consideration, these data showed a negative correlation (Pearson’s *r* = -0.19). As AGO1 binds to longer transcripts, we compared the lengths of these mRNAs and found that transcript lengths followed the order: AGO1+LIG co-targets > AGO1-specific targets > LIG-specific targets > targets of neither protein (Fig. 10d).

**Figure 10.**
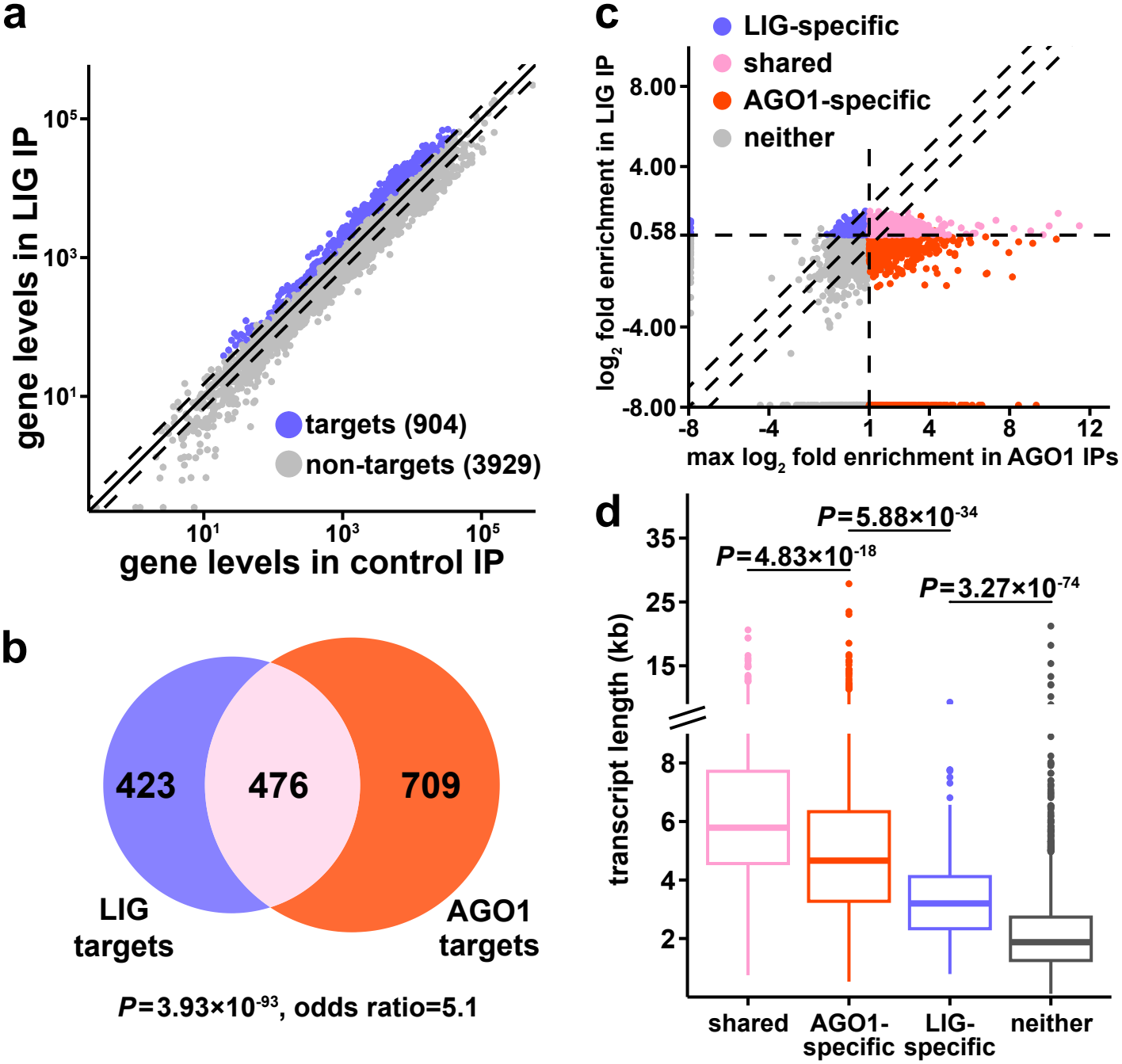
LIG interacts with the transcripts from 904 genes during the *Drosophila* MZT. (**a**) Scatterplot comparing transcript abundance in LIG IPs and negative-control IPs from 0-3 h embryos. LIG targets (blue) were defined as transcripts enriched >1.5-fold in LIG IPs relative to control IPs, with a Benjamini-Hochberg-adjusted *P* value < 0.05, (n = 3). (**b**) Venn diagram showing the overlap between LIG-bound transcripts and AGO1-bound transcripts identified in 0-2 h and/or 2-4 h embryos. Comparisons between AGO1 and LIG were restricted to the 4,796 genes expressed in both datasets, as defined by detection in the corresponding input samples. Of these, 3,188 were bound by neither. The Fisher’s exact test *P* value (Bonferroni corrected for the six comparisons detailed in Supplementary Table S6) and odds ratio for the overlap are indicated. (**c**) Comparison of transcript enrichment in AGO1 and LIG IPs for the same 4,796 genes. The x-axis shows the maximum enrichment in AGO1 IPs relative to control IPs across 0-2 h and 2-4 h embryo samples; the y-axis shows enrichment in LIG IPs relative to control IPs from 0-3 h embryos. Blue, red, grey, and pink points represent transcripts bound by LIG alone, AGO1 alone, neither protein, or both AGO1 and LIG, respectively. (**d**) Comparison of transcript lengths among the 4,796 transcripts, grouped as bound by both AGO1 and LIG, AGO1 alone, LIG alone, or neither protein (gene numbers as in b). Two-sided Wilcoxon rank-sum test *P* values that were Bonferroni corrected for three comparisons are indicated.

Next, we examined the expression trajectories of transcripts bound by AGO1, LIG or both. Shared and LIG-only targets showed large decreases in transcript levels between 2-2.5 h and 3-3.5 h (Fig. 11a), whereas AGO1-only targets behaved heterogeneously, with some decreasing more modestly and others increasing, resulting in higher levels at 3-4.5 h (Supplementary Fig. S9a). This could reflect less efficient degradation in the absence of LIG binding and/or zygotic transcription of some AGO1-only genes.

**Figure 11.**
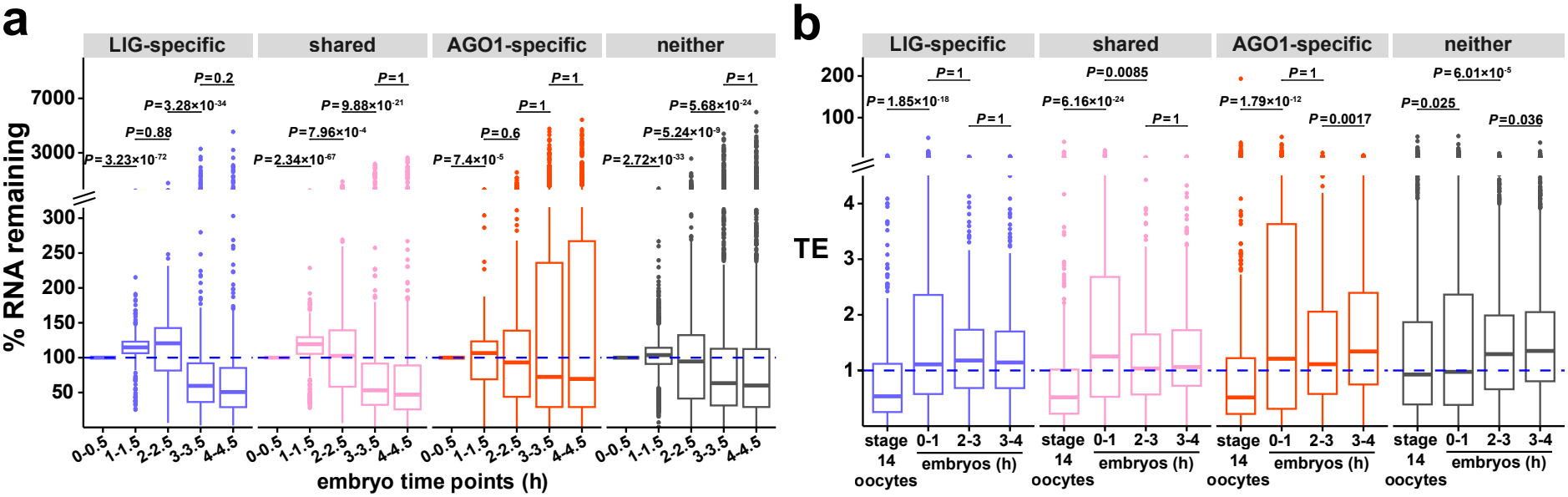
Expression and TE trajectories of AGO1- and LIG-bound transcripts. Transcripts were classified as bound by LIG alone, bound by both AGO1 and LIG, bound by AGO1 alone, or bound by neither protein. (**a**) RNA-seq data [60] were used to compare changes in RNA abundance between adjacent developmental time points within each transcript class. The percentage of RNA remaining across the time course is shown separately for each class. Comparisons of RNA abundances between classes at individual developmental time points are shown in Supplementary Fig. S9a. (**b**) Translational efficiencies (TEs) of the four transcript classes in stage 14 oocytes and during the first 4 h of embryogenesis were compared using published data [61]. TEs are shown separately for each class. Comparisons of TE between classes at each developmental stage are provided in Supplementary Fig. S9b. Two-sided Wilcoxon rank-sum test *P* values are indicated that were Bonferroni adjusted for 40 comparisons (16 in Fig. 11a and 24 in Supplementary Fig. S9a) and 36 comparisons (12 in Fig. 11b and 24 in Supplementary Fig. S9b).

We finally examined the TE of these groups (Fig. 11b and Supplementary Fig. S9b). Shared, LIG-only, and AGO1-only targets all had low TEs in stage 14 oocytes, and all three groups underwent a large increase in TE in 0-1 h embryos. At later time points, the TE of LIG-only targets showed no significant change, while the TE of AGO1-only targets increased between 2-3 h and 3-4 h. In contrast, the TE of shared targets decreased at 2-3 h relative to 0-1 h and remained at this reduced level at 3-4 h. Thus, while all three groups show increased TEs at the start of embryogenesis, only the shared targets subsequently showed a decline in TE.

### Targets of AGO1 and LIG overlap with those that are upregulated by the PNG kinase

The PNG kinase drives major changes in translation during the transition from stage 14 of oogenesis to the early embryo, with hundreds of mRNAs showing substantial changes in TE [59,61]. AGO1-bound and LIG-bound transcripts were enriched for mRNAs whose TEs increase during this transition and depend on PNG (AGO1: *P =* 1.8×10^-16^, odds ratio = 2.4, LIG: *P =* 9.6×10^-21^, odds ratio = 2.7, Supplementary Table S8). This enrichment remained significant when the transcripts were divided into AGO1-only, LIG-only, and AGO1+LIG co-targeted groups (*P* ≤ 2.1×10^-6^, odds ratios ≥ 1.9, Supplementary Table S9). By contrast, the targets of SMG and ORB2 were depleted for these mRNAs, while the targets of PUM, BRAT and RIN were neither enriched nor depleted (Supplementary Table S8). These data reveal a significant association between transcripts associated with AGO1 and/or LIG and PNG’s role in their translational regulation.

### AGO1 and LIG co-regulate *bcd* mRNA during the MZT

Our data identify *bcd* mRNA as a co-target of AGO1 and LIG. BCD protein is a transcription factor that is essential for embryonic patterning [79]. Because *bcd* mRNA is localized to the anterior of the embryo, BCD protein forms an anterior-posterior concentration gradient that differentially activates target gene expression.

To explore the roles of AGO1 and LIG in *bcd* regulation, we examined the expression of *bcd* mRNA and protein in single *lig*-knockdown, single *AGO1*-knockdown, and double-knockdown embryos. Females carried a UAS-shRNA transgene against *lig*, and its expression was driven by the same Gal4 transactivator used above, which was expressed during oogenesis. Mating these females to males carrying the UAS-shRNA transgene against *AGO1* allowed the same Gal4 transactivator to knock down AGO1 once zygotic transcription began in the embryo. Each RNAi construct had a corresponding lexA shRNA transgene that served as its negative control. After confirming that maternal *lig* RNAi was sufficient to reduce LIG protein levels throughout the MZT (Supplementary Fig. S10), we collected embryos at 1-hour intervals over the first four hours of embryogenesis, then quantified *bcd* mRNA levels by RT-qPCR and BCD protein levels by western blot. Approximately 3-7% *bcd* mRNA was present in 3-4 h embryos in control knockdown and single knockdown embryos. In contrast, ∼36% of *bcd* mRNA remained in double-knockdown embryos at the same time point (Fig. 12a). In addition, BCD protein was present at significantly higher levels at the 3-4 h time point in double-knockdown embryos compared to single-knockdown and control-knockdown embryos (Fig. 12b-c). Together, these results suggest that AGO1 and LIG cooperate to promote *bcd* mRNA clearance, thus restricting the expression of BCD protein during the MZT.

**Figure 12.**
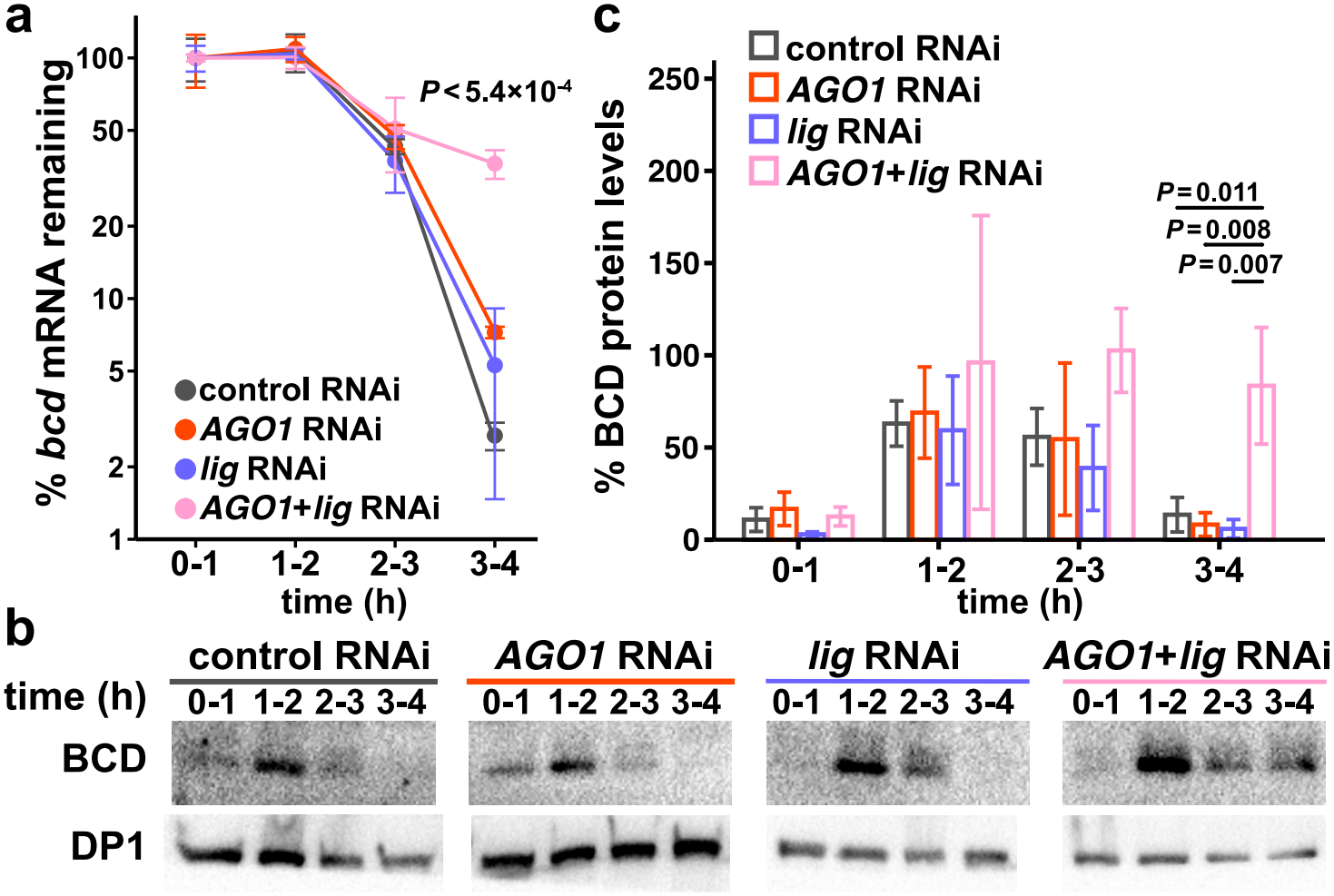
AGO1 and LIG regulate *bcd* mRNA decay during the MZT. Total RNA and protein were isolated from embryos depleted of AGO1, LIG, or both proteins, as well as control-knockdown embryos, at the indicated time intervals. **(a)** *bcd* mRNA abundance was quantified by RT-qPCR and normalized to *RpL32* mRNA. Values are expressed relative to the mean value in 0-1 h embryos, which was set to 100%. The indicated *P* value at 3-4 h applies to all three pairwise comparisons between *AGO1*+*lig* RNAi and control, *AGO1* only RNAi, or *lig* only RNAi. **(b)** Representative immunoblots showing BCD and DP1 protein levels. **(c)** Quantification of BCD protein abundance from immunoblots, expressed as a percentage of the DP1 loading control (i.e., BCD signal/DP1 signal × 100). For (a) and (c), n = 3, error bars represent standard deviation, and one-sided Student’s *t*-test *P* values are indicated.

## Discussion

Our analysis has defined the RNA and protein interaction landscapes of AGO1 during the *Drosophila* MZT and identified roles for AGO1 in the timely clearance of two essential developmental regulators, *smg* and *bcd*. AGO1-associated RNAs display characteristic sequence and structural features, developmental RNA-abundance and translational-efficiency trajectories, and overlaps with other embryonic RBPs. Together, our observations place AGO1 within a broader network of post-transcriptional control in the early embryo.

AGO1-associated transcripts contain more predicted miRNA seed matches in absolute number than unbound transcripts and, on average, their predicted sites are more accessible and form more favourable miRNA-RNA duplexes. These properties are consistent with established determinants of miRNA target recognition [63–65]. The increase in seed-match number is largely explained by transcript length: AGO1-associated RNAs are longer overall and have longer 5′ UTRs, ORFs, and 3′ UTRs, whereas seed-match density shows little or no difference after length normalization. Thus, longer transcripts are more likely to contain multiple sites for miRNAs expressed in the embryo.

However, it should be emphasized that, even after length normalization, the seeds in AGO1 targets have higher accessibility and more favourable free energy than in non-targets. Interestingly, RNA length itself does not appear to be a universal determinant of *trans*-acting factor association. Indeed, while BRAT and ORB2 preferentially associate with longer RNAs, PUM and RIN favour shorter RNAs and SMG shows no length preference. Defining the molecular mechanisms underlying the role of length in target RNA recognition will be important for understanding why distinct post-transcriptional regulators bind different transcript populations.

Comparing transcripts bound by different combinations of factors revealed distinct regulatory trajectories. BRAT-only, ORB2-only and their respective AGO1-shared targets decreased in abundance at 2-2.5 h, whereas AGO1-only targets declined mainly at 3-3.5 h. The groups also differed in TE between stage 14 oocytes and 0-1 h embryos: AGO1-only and AGO1+BRAT targets increased, BRAT-only targets did not, ORB2-only targets decreased, and AGO1+ORB2 targets were largely unchanged. Because binding was defined in embryos, these groups show that embryonic binding status correlates with distinct TE trajectories. It does not show when each factor first associates with a transcript or which factor drives the outcome. AGO1- and LIG-bound mRNAs also tend to have low TEs in stage 14 oocytes and a marked TE increase in 0-1 h embryos. They are enriched among mRNAs whose TE increase depends on PNG. How AGO1 and LIG relate to PNG-dependent translational control remains to be determined.

Our results also connect AGO1 to RNA clearance later in the MZT. AGO1 targets are enriched among maternal transcripts that require zygotic factors for degradation. Our data showing that AGO1 contributes to the clearance of *smg* and *bcd* mRNAs, both of which are degraded via mechanisms that require zygotic transcription [7,22] are consistent with such a role. *smg* mRNA is particularly interesting, as its expression is controlled by several post-transcriptional and post-translational regulators [4,7,23,24]. With regard to the former, our recent work has shown that both BRAT and PUM are required to destabilize *smg* mRNA and that failure to do so results in ectopic SMG protein expression [7]. Because persistent SMG drives inappropriate degradation of hundreds of RNAs [7], its ectopic expression after AGO1 depletion or *miR-309* cluster deletion is likely to have similarly broad consequences. Thus, the combined efforts of AGO1/miRNAs, BRAT and PUM indirectly ensure the composition and expression level of the embryo’s transcriptome.

The regulation of *bcd* mRNA reveals a different relationship between AGO1 and another key developmental regulator. Depletion of either AGO1 or LIG alone has little effect on *bcd* mRNA abundance at 3-4 h, whereas combined depletion results in substantial stabilization of the *bcd* mRNA and increased BCD protein levels at this time point. These results suggest redundancy in the role of AGO1 and LIG in *bcd* mRNA clearance. It remains unknown whether prolonged BCD expression changes the timing or spatial pattern of BCD-dependent transcription.

The breadth of the AGO1 target set suggests several biological functions. AGO1-bound mRNAs are enriched for genes encoding transcriptional and chromatin regulators (including *bcd*), raising the possibility that AGO1 indirectly influences the embryonic transcriptome by regulating the expression of these proteins. Other targets encode components involved in spindle function, centrosomes, actin organization and membrane dynamics. These groups are pertinent to the rapid syncytial nuclear divisions and subsequent cellularization of the embryo; the mitotic group is also consistent with previously reported nuclear-division defects associated with reduced AGO1 function [66]. Related observations in human cells further link Argonaute proteins to the cell-division machinery: AGO2 localizes to centrosomes, mitotic spindles and cytokinetic bridges [80], and perturbing AGO2 levels causes chromosomal and cytokinetic abnormalities [81]. Together, these observations are consistent with a conserved role for Argonaute proteins in maintaining the fidelity of cell division.

Our analysis of the AGO1 protein interactome raises a related possibility. AGO1 target mRNAs are significantly over-represented among those encoding proteins that interact with AGO1 in an RNA-independent manner. AGO1 may therefore regulate the expression of proteins with which it interacts. GW is a particularly interesting candidate for such a relationship because it is a key partner in miRISC-mediated repression [18,19], and both its protein and its mRNA associate with AGO1. Whether AGO1 regulates GW abundance, and whether this feeds back on miRISC activity, remain to be tested.

AGO1 associates with many components of the mitotic apparatus and cellularization machinery, as well as with the mRNAs that encode them, suggesting that it may regulate these mRNAs at the sites where their proteins function. Such local control by trans-acting RBPs has been described in several contexts. In *Xenopus* embryos, the cytoplasmic polyadenylation element-binding protein controls the translation of cyclin B1 mRNA at the mitotic apparatus, and failure to do so results in abnormal spindles and centrosomes [82]. In *Drosophila* embryos, mRNAs encoding centrosome and cell-cycle regulators, including *CycB*, *Plp* and *Cen*, localize to centrosomes in a cell-cycle-dependent manner [83]. The RBP FMR1 is a component of centrosomal *Cen* mRNA granules and limits both the localization of *Cen* mRNA and the level of CEN protein, and mislocalizing *Cen* mRNA disrupts spindle organization and embryonic viability. The CPEB-family protein ORB2 likewise promotes Polo expression and centrosome maturation in *Drosophila* neural stem cells, through translational activation via CPE motifs in the *polo* 3′ UTR [84]. Another possibility is that AGO1 performs functions at these structures beyond its established role in miRNA-mediated RNA regulation.

Our findings extend the known functions of LIG in RNA regulation. LIG interacts with AGO1, binds many of the same embryonic mRNAs, and contributes with AGO1 to *bcd* mRNA clearance. LIG-bound transcripts also show a marked increase in TE in early embryos and are subsequently degraded. The human LIG ortholog, UBAP2L, has been implicated in promoting translation [85], while the *C. elegans* protein, PQN-59, has been reported to antagonize miRNA-mediated repression [86]. Our finding that LIG contributes to *bcd* clearance together with AGO1 suggests that the functionality of members of this protein family may depend on the organism, developmental stage, and target RNA.

Finally, it is worth emphasizing that in this and our earlier studies we have identified the targets of only a small fraction of the RBPs expressed during the fly MZT. Even so, pairwise comparisons have enabled us to partition transcripts into groups with distinct post-transcriptional outcomes. This indicates that the combination of factors associated with any particular RNA contains information about its developmental fate. Individual transcripts are likely to encounter many regulators over their lifetimes [87–89], so the groups defined here represent an initial view of what is likely to be a larger, considerably more complex set of regulatory networks. Expanding these profiles and testing the effects of combined perturbations should reveal how overlapping post-transcriptional inputs produce diverse regulatory outcomes during the MZT, providing a model for network structure and function in other contexts.

## Acknowledgements

Stocks obtained from the Bloomington *Drosophila* Stock Center (NIH P40OD018537) and the Kyoto *Drosophila* Stock Center at the Kyoto Institute of Technology were used in this study. We thank James Willis from the support team of the Trillium Cluster (the Digital Research Alliance of Canada) for modifying the original code of RNAhybrid-2.1.2 and enabling its proper compilation. We thank Drs. Haruhiko Siomi, Mikiko Siomi, Paul Macdonald, Lei Zhang, and Elisa Izaurralde for their gifts of antibodies.

Perplexity Computer (Perplexity AI; underlying model Gemini 4 Neon, Google) was used to proofread the manuscript for grammar and consistency and to independently re-check selected statistical tests and figure-data correspondence. All analyses, interpretations and text were generated and verified by the authors, who take full responsibility for the content.

## Author contributions

Zhuyi Wang (Conceptualization [supporting], Data curation [lead], Formal analysis [lead], Investigation [lead], Methodology [lead], Software [lead], Visualization [lead], Writing-original draft [lead], Writing-review & editing [supporting]), Harrison W. Smith (Investigation [supporting], Methodology [supporting]), Hua Luo (Investigation [supporting]), Xin Li (Investigation [supporting]), Samuel G. Salamun (Investigation [supporting]), Sichun Lin (Data curation [supporting], Investigation [supporting]), John M. McLaughlin (Investigation [supporting]), Natalie Y.T. Au (Investigation [supporting]), Sachdev S. Sidhu (Methodology [supporting]), Trevor F. Moraes (Supervision [supporting]), Diana P. Bratu (Conceptualization [supporting], Funding acquisition [supporting], Supervision [supporting]), Stéphane Angers (Supervision [supporting]), Julie M. Claycomb (Funding acquisition [supporting], Supervision [supporting], Writing-review & editing [supporting]), Howard D. Lipshitz (Funding acquisition [supporting], Supervision [supporting], Writing-review & editing [supporting]), and Craig A. Smibert (Conceptualization [lead], Funding acquisition [lead], Project administration [lead], Supervision [lead], Writing-original draft [supporting], Writing-review & editing [lead]).

## Conflict of interest

None declared.

## Funding

This work was supported by grants from the Canadian Institutes of Health Research to C.A.S. (PJT-159494), H.D.L. (PJT-190124) and J.M.C. (PJT-186154 and PJT-178076), the Natural Sciences and Engineering Research Council of Canada to C.A.S. (RGPIN-435985) and the National Science Foundation to D.P.B. (1149738). Z.W. was supported in part by University of Toronto Open Fellowships.

## Notes

### Competing Interest Statement

The authors have declared no competing interest.

