## Supplementary data for "Argonaute 1 regulates *smaug* mRNA and acts with Lingerer to control *bicoid* mRNA during the *Drosophila* maternal-to-zygotic transition"

### Supplementary figures and tables

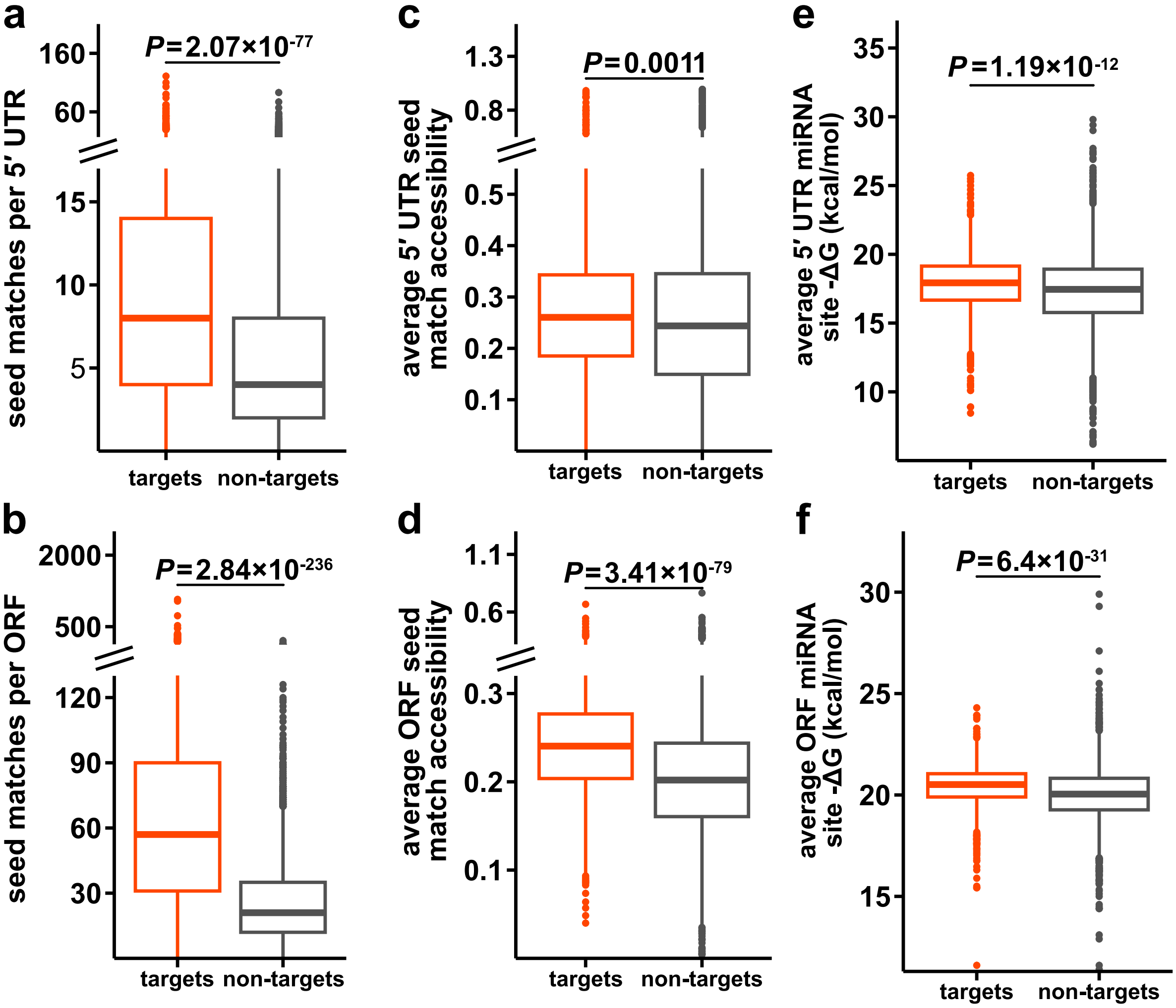



**Supplementary Figure S1. AGO1 targets harbour more and better predicted miRNA binding sites in their 5′ UTRs and ORFs.**
(**a** and **b**) The number of predicted miRNA seed-match sites per 5′ UTR (**a**) and per ORF (**b**). (**c** and **d**) Mean predicted accessibility of seed-match sites within 5′ UTRs (**c**) and ORFs (**d**). (**e** and **f**) Average predicted binding-site free energy ($-\Delta G$) for miRNA-RNA duplexes in 5′ UTRs (**e**) and ORFs (**f**). Each feature—number of seed matches per transcript, average seed match accessibility, and average $-\Delta G$—was calculated separately for full transcripts and 3′ UTRs (Fig. 3), as well as ORFs, and 5′ UTRs (displayed here). As such, the indicated two-sided Wilcoxon rank-sum test *P* values were Bonferroni corrected for four comparisons.

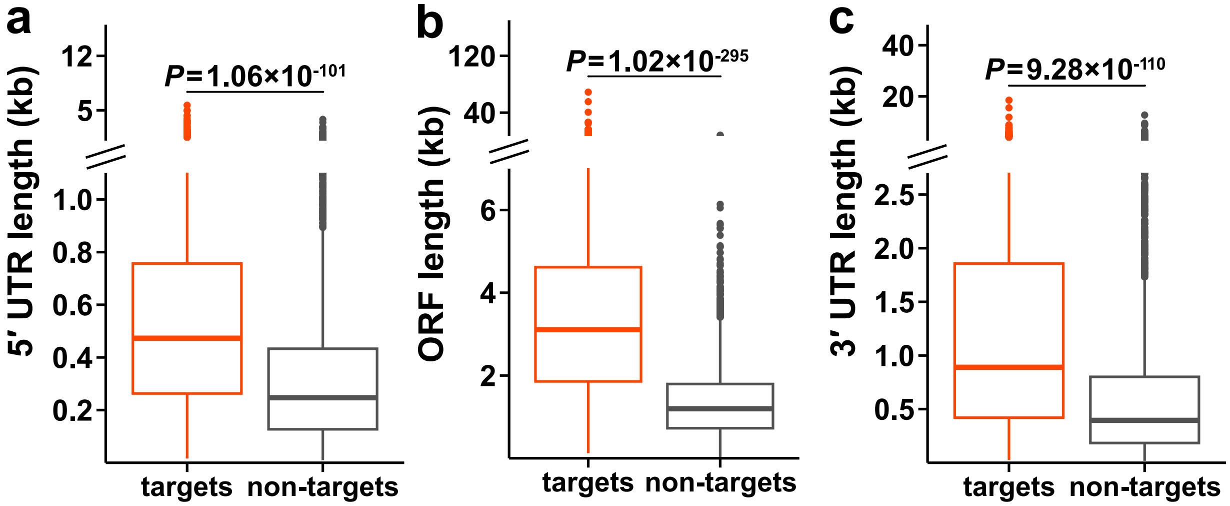



**Supplementary Figure S2. AGO1 targets have longer 5′ UTRs, ORFs and 3′ UTRs.**
The lengths of the 5′ UTRs (**a**), ORFs (**b**) and 3′ UTRs (**c**) of AGO1 target transcripts and non-targets are shown, while the full lengths of target and non-target transcripts are shown in Fig. 4a. As such, the two-sided Wilcoxon rank-sum test $P$ values shown here were Bonferroni corrected for four comparisons.

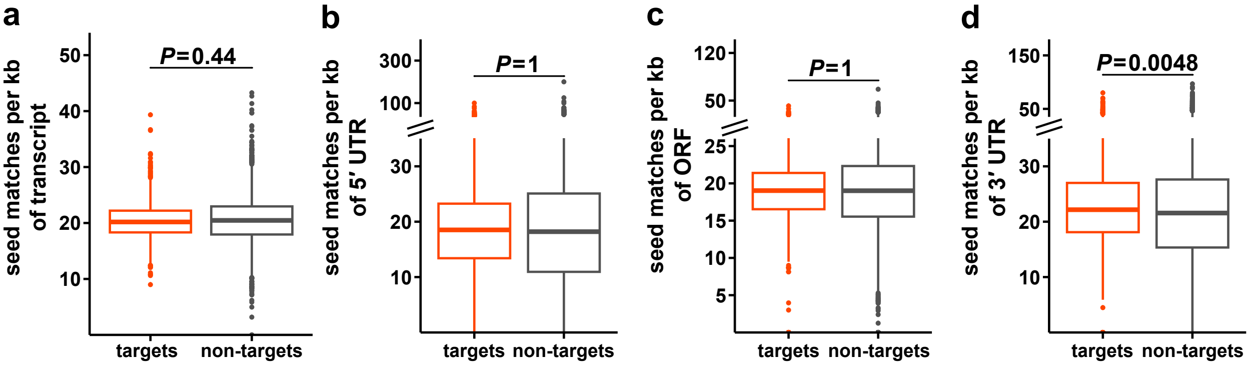



**Supplementary Figure S3. AGO1 targets are largely not enriched for predicted miRNA seeds after length normalization.**
The number of seed matches per kb of the full transcripts (**a**), 5′ UTRs (**b**), ORFs (**c**) and 3′ UTRs (**d**) of AGO1 target transcripts and non-targets. $P$ values were calculated using two-sided Wilcoxon rank-sum tests and adjusted for four comparisons using the Bonferroni method.

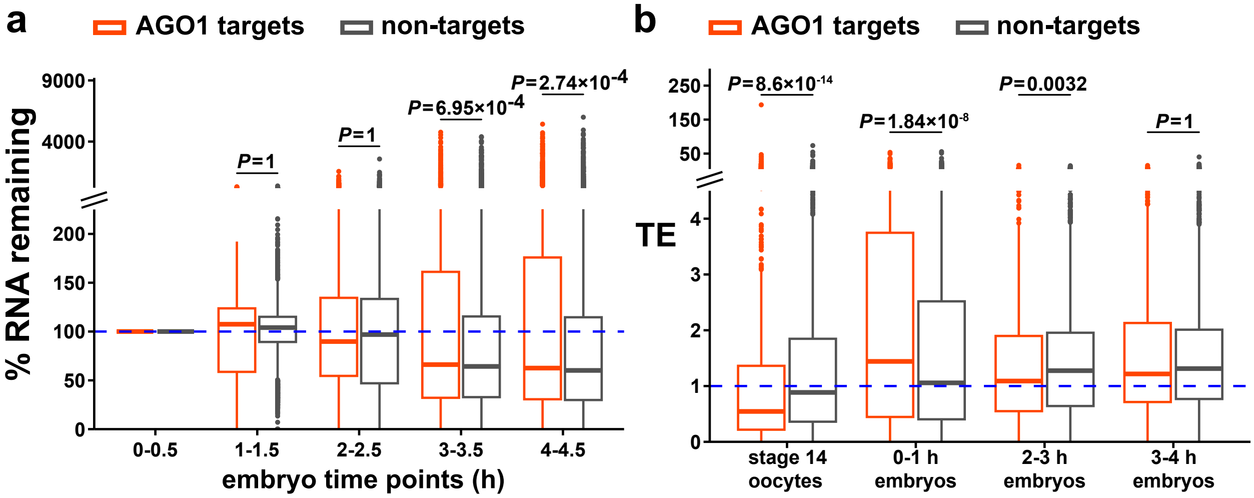


**Supplementary Figure S4. AGO1 target transcripts are destabilized and translationally regulated.**
(**a**) RNA-seq data [1] were used to compare the abundance of AGO1-bound target transcripts and non-target transcripts at individual time points over the first 4.5 h of embryogenesis. (**b**) TEs of AGO1 targets and non-targets in stage 14 oocytes and during the first 4 h of embryogenesis were compared to one another at each developmental stage using published data [2]. Two-sided Wilcoxon rank-sum test *P* values are indicated that were Bonferroni corrected for twelve comparisons (eight in Fig. 5a and four in Supplementary Fig. S4a) and ten comparisons (six in Fig. 5b and four in Supplementary Fig. S4b).

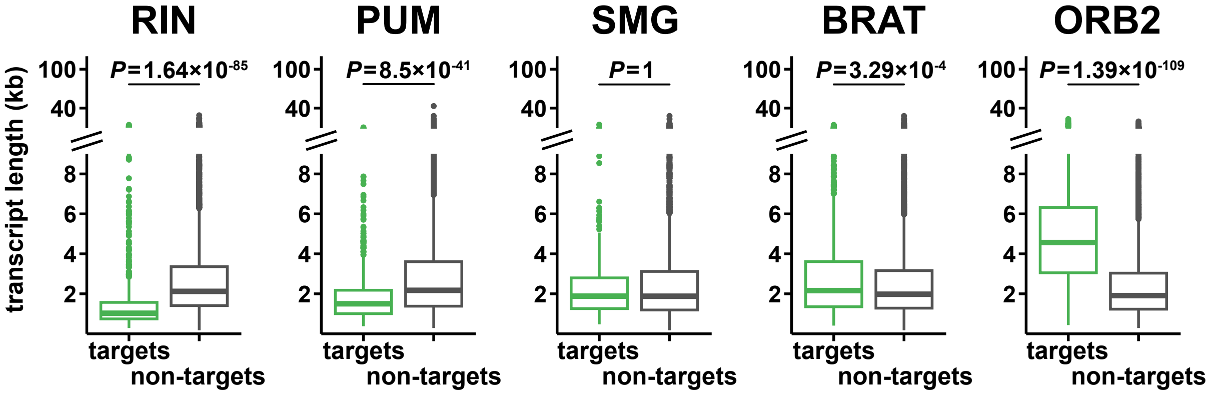


**Supplementary Figure S5. Sequence lengths of target and non-target transcripts of *Drosophila* RIN, PUM, SMG, BRAT and ORB2 during the MZT.**
Comparison of sequence length between targets and non-targets of RIN [3], PUM [4], SMG [5], BRAT [6], ORB2 [7]. Two-sided Wilcoxon rank-sum test *P* values that were Bonferroni corrected for five comparisons are indicated.

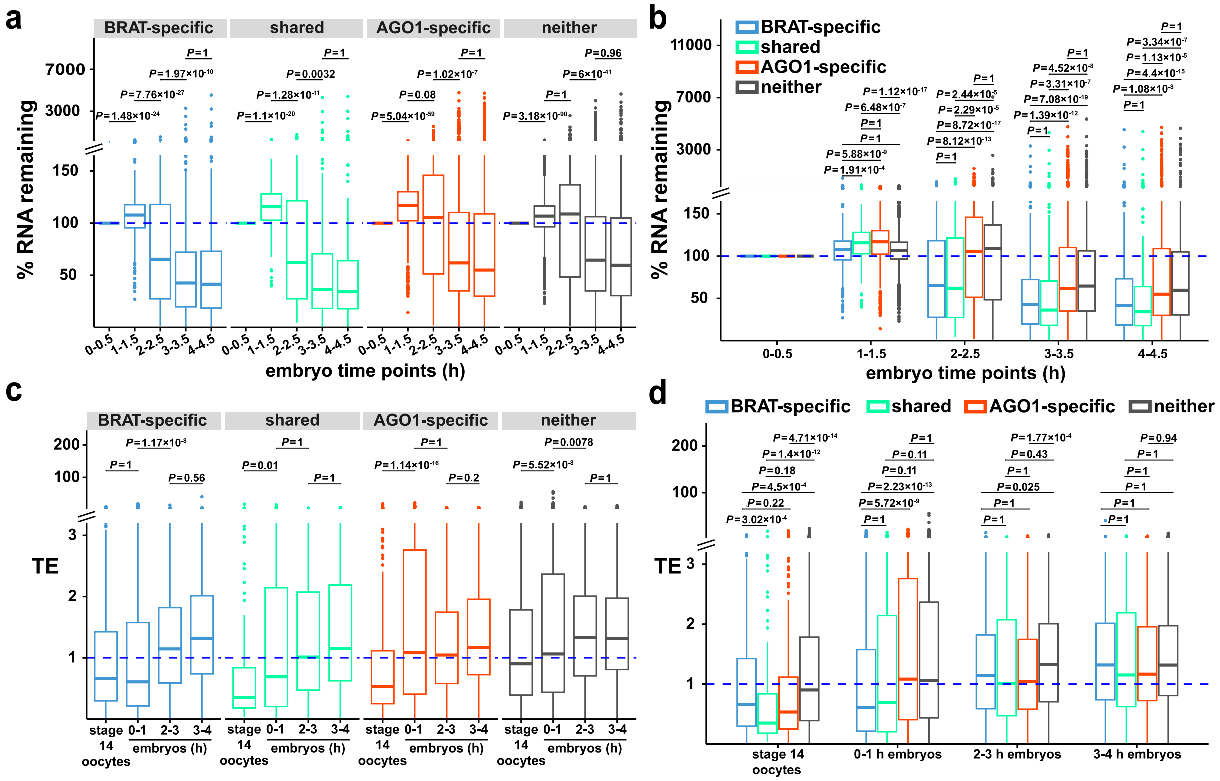


**Supplementary Figure S6. The expression and TE trajectories of AGO1 and BRAT target transcripts.**
Transcripts were classified as bound by BRAT alone, bound by both AGO1 and BRAT, bound by AGO1 alone, or bound by neither protein. (**a, b**) RNA-seq data [1] were used to compare RNA abundance among these transcript classes during the first 4.5 h of embryogenesis. (**a**) Changes in RNA abundance between adjacent developmental time points. (**b**) RNA abundance at each developmental time point. (**c, d**) TE data [2] of the four transcript classes were compared in stage 14 oocytes and during the first 4 h of embryogenesis. (**c**) Changes in TE between adjacent developmental time points. (**d**) TE at each developmental time point. Two-sided Wilcoxon rank-sum test $P$ values are indicated that were Bonferroni corrected for 40 (a+b) and 36 (c+d) comparisons, respectively.

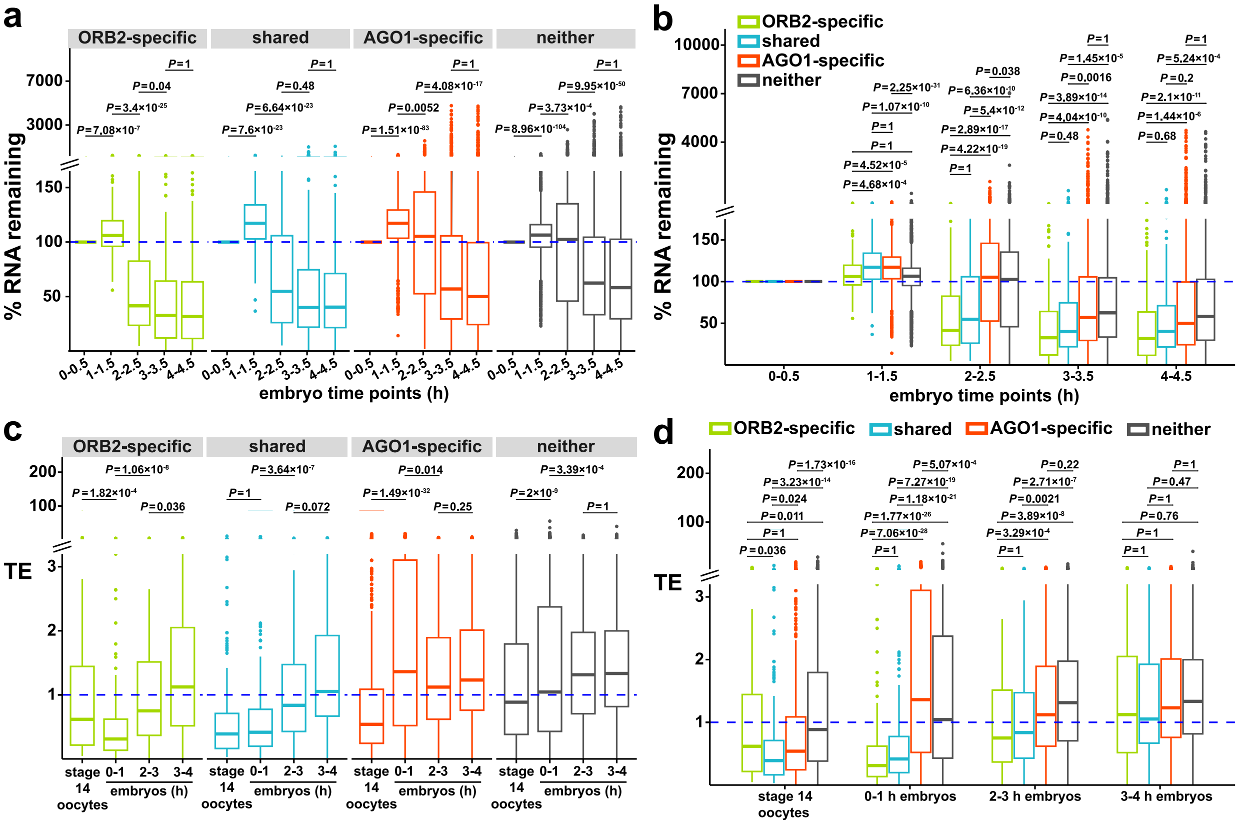



**Supplementary Figure S7. The expression and TE trajectories of AGO1 and ORB2 target transcripts.**

Transcripts were classified as bound by ORB2 alone, bound by both AGO1 and ORB2, bound by AGO1 alone, or bound by neither protein. (**a**, **b**) RNA-seq data [1] were used to compare RNA abundance among these transcript classes during the first 4.5 h of embryogenesis. (**a**) Changes in RNA abundance between adjacent developmental time points. (**b**) RNA abundance at each developmental time point. (**c**, **d**) TE data [2] of the four transcript classes were compared in stage 14 oocytes and during the first 4 h of embryogenesis. (**c**) Changes in TE between adjacent developmental time points. (**d**) TE at each developmental time point. Two-sided Wilcoxon rank-sum test $P$ values are indicated that were Bonferroni adjusted for 40 (a+b) and 36 (c+d) comparisons, respectively.

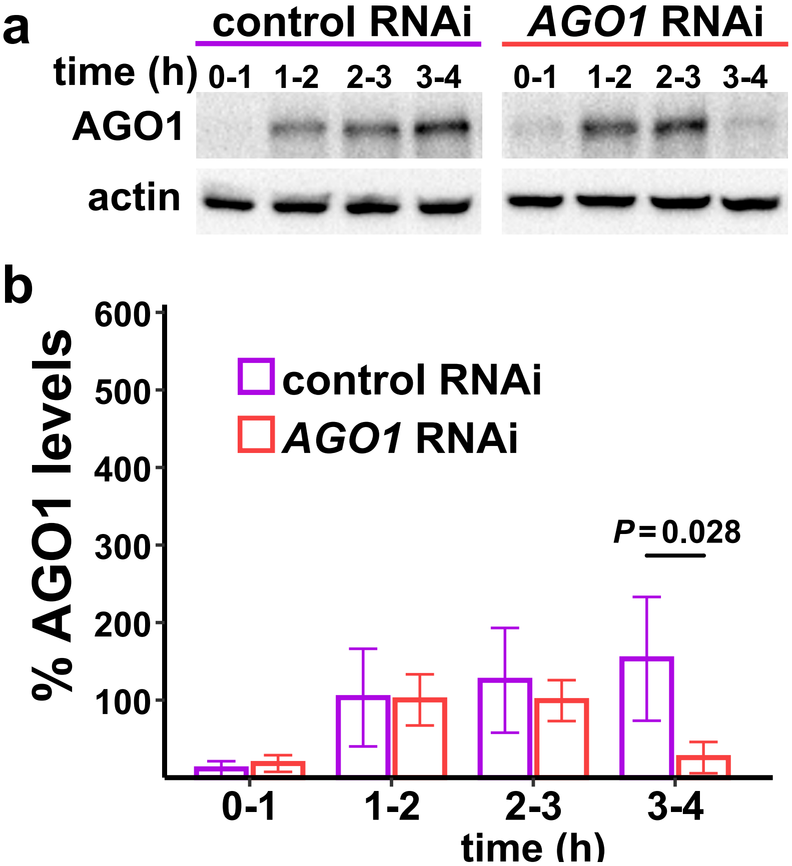


**Supplementary Figure S8. An shRNA against *AGO1* reduces AGO1 protein levels.**
Embryos were collected at the indicated intervals, with expression of an shRNA against *AGO1* beginning at the onset of zygotic transcription. Embryos expressing an shRNA against mCherry served as a negative control. (**a**) AGO1 protein levels were assessed by western blot. (**b**) Quantification of AGO1 protein abundance from immunoblots, expressed as a percentage of the actin loading control (i.e., AGO1 signal/actin signal × 100). $n = 3$; error bars represent standard deviation, and one-sided Student’s *t*-test *P* values are indicated.

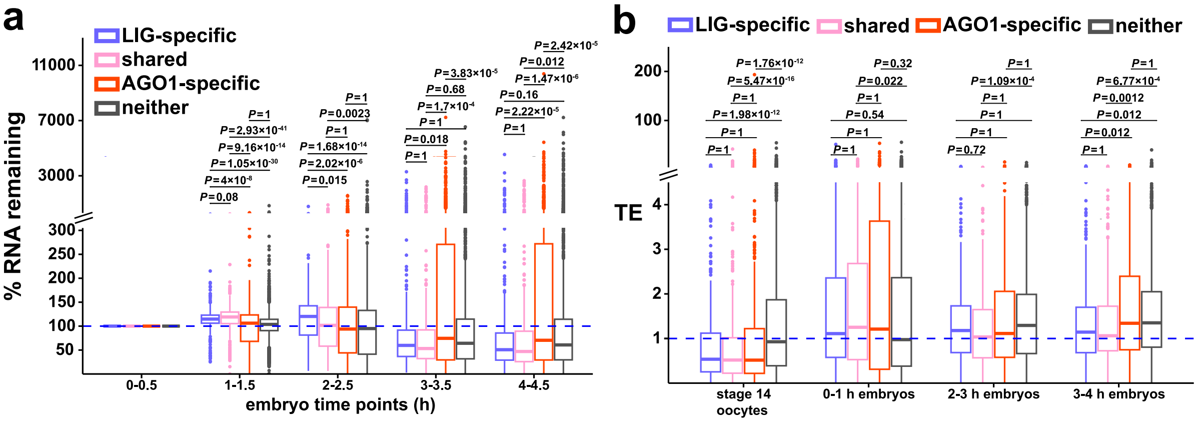


**Supplementary Figure S9. Expression and TE trajectories of AGO1- and LIG-bound transcripts.**

Transcripts were classified as bound by LIG alone, bound by both AGO1 and LIG, bound by AGO1 alone, or bound by neither protein. (**a**) RNA-seq data [1] were used to compare RNA abundance between these classes at the indicated time points over the first 4.5 h of embryogenesis. (**b**) TE data [2] for the four transcript classes were compared in stage 14 oocytes and at the indicated embryonic time points. Two-sided Wilcoxon rank-sum test $P$ values are indicated that were Bonferroni adjusted for 40 comparisons (16 in Fig. 11a and 24 in Supplementary Fig. S9a) and 36 comparisons (12 in Fig. 11b and 24 in Supplementary Fig. S9b).

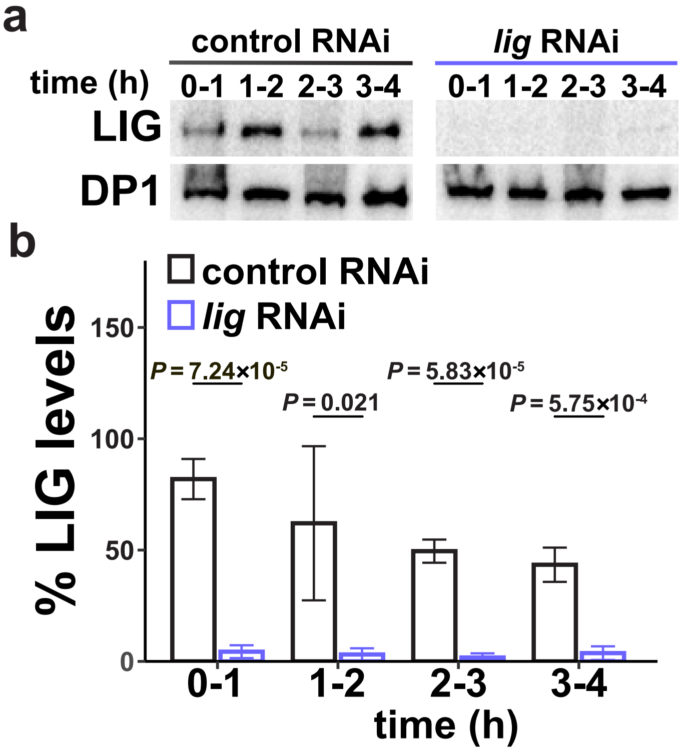


**Supplementary Figure S10. An shRNA against *lig* knocks down LIG protein during the MZT.**

Embryos were collected at the indicated time points during the first four hours of embryogenesis from mothers that expressed an shRNA targeting *lig* or a control shRNA targeting lexA. (**a**) LIG protein levels assessed by western blot. (**b**) Quantification of LIG protein abundance from immunoblots, expressed as a percentage of the DP1 loading control (i.e., LIG signal/DP1 signal × 100). n = 3, error bars represent standard deviation and one-sided Student’s *t*-test *P* values are indicated.

**Supplementary Table S1. Primers for reverse transcription.**

| miRNA | Primer |
| --- | --- |
| miR-309-3p | 5′-CTCAACTGGTGTCGTGGAGTCGGCAATTCAGTTGAGTAGGACAA-3′ |
| miR-13b-3p | 5′-CTCAACTGGTGTCGTGGAGTCGGCAATTCAGTTGAGACTCGTCA-3′ |
| miR-79-3p | 5′-CTCAACTGGTGTCGTGGAGTCGGCAATTCAGTTGAGATGCTTTG-3′ |
| miR-1-3p | 5′-CTCAACTGGTGTCGTGGAGTCGGCAATTCAGTTGAGCTCCATAC-3′ |

**Supplementary Table S2. Primers for qPCR.**

| miRNA or mRNA | Forward primer | Reverse primer |
| --- | --- | --- |
| miR-309-3p | 5′-ACACTCCAGCTGGGGCACTGGGTAAAGTTT-3′ | 5′-CTCAAGTGTCGTGGAGTCGGCAA-3′ |
| miR-13b-3p | 5′-ACACTCCAGCTGGGTATCACAGCCATTTTG-3′ | 5′-CTCAAGTGTCGTGGAGTCGGCAA-3′ |
| miR-79-3p | 5′-ACACTCCAGCTGGGTAAAGCTAGATTACCA-3′ | 5′-CTCAAGTGTCGTGGAGTCGGCAA-3′ |
| miR-1-3p | 5′-ACACTCCAGCTGGGTGGAATGTAAAGAAGT-3′ | 5′-CTCAAGTGTCGTGGAGTCGGCAA-3′ |
| *smg* | 5′-GGTTGGATCTGCAGTTTTGC-3′ | 5′-TGGTTGCGTTGACGCTCTTA-3′ |
| *RpL32* | 5′-CTAAGCTGTCGCACAAATGGC-3′ | 5′-ACTTCTTGAATCCGGTGGGC-3′ |
| *bcd* | 5′-GCCTGGATGAGAGGCGTGTT-3′ | 5′-CCCTGGGAACCATTTACACGGA-3′ |

**Supplementary Table S3. Predicted miRNA binding sites in the *smg* 3′ UTR.**

| miRNA | seed 6mer | # of GU base pairs in seed duplex | Seed binding site location in the *smg-RB* 3′ UTR | Lowest free energy (kcal/mol)^ | miRNA levels in 0-2 h/2-4 h embryos (RPM) [8] |
| --- | --- | --- | --- | --- | --- |
| dme-miR-10-3p | AAAUUC | 1 | 356-361 | -17.9 | 445/2602 |
| dme-miR-14-3p | CAGUCU | 0 | 137-142 | -16.7 | 9099/7001 |
| dme-miR-282-3p | CAUAGC | 1 | 554-559 | -15.7 | 2027/2750 |
| dme-miR-286-3p* | GACUAG | 1 | 508-513 | -20.4 | 5348/55089 |
| dme-miR-305-5p | UUGUAC | 1 | 965-970 | -16.4 | 1920/2459 |
| dme-miR-305-5p | UUGUAC | 1 | 721-726 | -16.3 | 1920/2459 |
| dme-miR-4-3p* | UAAAGC | 0 | 505-510 | -15.3 | 329/2761 |
| dme-miR-9a-5p | CUUUGG | 1 | 302-307 | -20.5 | 1373/14382 |
| dme-miR-9b-5p | CUUUGG | 1 | 302-307 | -24.8 | 29382/43897 |
| dme-miR-9c-5p | CUUUGG | 1 | 302-307 | -16.4 | 6265/9173 |

*miR-309 cluster encoded

^ predicted by RNAhybrid-2.1.2 [9,10]

**Supplementary Table S4. Overlap of AGO1-bound genes with the genes defined in Thomsen *et al.* (2010) [11].**

| Thomsen et al., class | Total # of genes analyzed | # of shared genes | # of AGO1 only bound genes | # of genes only in the Thomsen class | Fisher’s exact test *P* value* | Odds Ratio | Comment |
|---|---|---|---|---|---|---|---|
| I (stable) | 3142 | 145 | 540 | 779 | $3.0 \times 10^{-7}$ | 0.58 | Depleted |
| II (maternal decay only) | 3142 | 50 | 635 | 199 | 1 | 0.89 | Neither enriched nor depleted |
| III (maternal decay+ zygotically transcribed) | 3142 | 38 | 647 | 132 | 1 | 1 | Neither enriched nor depleted |
| IV (zygotic decay only) | 3142 | 263 | 422 | 612 | $5.9 \times 10^{-11}$ | 1.9 | Enriched |
| V (maternal+ zygotic decay) | 3142 | 189 | 496 | 735 | 1 | 0.89 | Neither enriched nor depleted |

**P* values are Bonferroni-corrected for five comparisons

**Supplementary Table S5. Overlap of AGO1-bound genes with the targets of RBPs during the *Drosophila* MZT.**

| RBP | Total # of genes analyzed | # of shared genes | # of AGO1 only bound genes | # of RBP only bound genes | Fisher’s exact test *P* value* | Odds Ratio | Comment |
|---|---|---|---|---|---|---|---|
| PUM **[4]** | 4449 | 49 | 1081 | 343 | $3.9 \times 10^{-10}$ | 0.39 | Depleted |
| RIN **[3]** | 3425 | 35 | 695 | 257 | $1.3 \times 10^{-4}$ | 0.48 | Depleted |
| SMG [5] | 2607 | 29 | 447 | 177 | 0.55 | 0.72 | Neither enriched nor depleted |
| BRAT **[6]** | 3425 | 185 | 545 | 519 | 0.0022 | 1.4 | Enriched |
| ORB2 **[7]** | 4049 | 181 | 724 | 175 | $1.2 \times 10^{-34}$ | 4.2 | Enriched |

**P* values are Bonferroni-corrected for five comparisons

**Supplementary Table S6. Overlap of LIG-bound genes with the targets of various post-transcriptional regulators during the *Drosophila* MZT.**

| Post-transcriptional regulator | Total # of genes analyzed | # of shared genes | # of LIG only bound genes | # of regulator only bound genes | Fisher’s exact test *P* value* | Odds Ratio | Comment |
| --- | --- | --- | --- | --- | --- | --- | --- |
| PUM **[4]** | 4378 | 35 | 840 | 352 | $8.7×10^{-9}$ | 0.37 | Depleted |
| SMG [5] | 2593 | 13 | 477 | 188 | $1.7×10^{-6}$ | 0.28 | Depleted |
| BRAT **[6]** | 3406 | 105 | 570 | 597 | 0.0014 | 0.66 | Depleted |
| ORB2 **[7]** | 4017 | 86 | 702 | 269 | 0.15 | 1.3 | Neither enriched nor depleted |
| RIN **[3]** | 3406 | 54 | 621 | 237 | 1 | 0.92 | Neither enriched nor depleted |
| AGO1 (this study) | 4796 | 476 | 423 | 709 | $3.9×10^{-93}$ | 5.1 | Enriched |

**P* values are Bonferroni-corrected for six comparisons

**Supplementary Table S7. Overlap of LIG-bound genes with the genes defined in Thomsen *et al.* (2010) [11].**

| Thomsen et al., class | Total # of genes analyzed | # of shared genes | # of LIG only bound genes | # of genes only in the Thomsen class | Fisher’s exact test *P* value* | Odds Ratio | Comment |
|---|---|---|---|---|---|---|---|
| I (stable) | 3112 | 199 | 420 | 715 | 0.47 | 1.2 | Neither enriched nor depleted |
| II (maternal decay only) | 3112 | 20 | 599 | 224 | $1.3×10^{-6}$ | 0.34 | Depleted |
| III (maternal decay+ zygotically transcribed) | 3112 | 11 | 608 | 156 | $6.2×10^{-6}$ | 0.27 | Depleted |
| IV (zygotic decay only) | 3112 | 273 | 346 | 594 | $1.1×10^{-21}$ | 2.5 | Enriched |
| V (maternal+ zygotic decay) | 3112 | 116 | 503 | 804 | $6.2×10^{-11}$ | 0.48 | Depleted |

**P* values are Bonferroni-corrected for five comparisons

**Supplementary Table S8. Overlaps between post-transcriptional regulator bound mRNAs and those whose TEs increase in a PNG-dependent manner upon egg activation [12].**

| Post-transcriptional regulator | Total # of genes analyzed | # of shared genes | # of genes that are only PNG-dependent | # of regulator only bound genes | Fisher’s exact test *P* value* | Odds Ratio | Comment |
|---|---|---|---|---|---|---|---|
| SMG [5] | 3618 | 4 | 517 | 264 | $5.1×10^{-13}$ | 0.083 | Depleted |
| ORB2 **[7]** | 5241 | 25 | 669 | 359 | $1.1×10^{-4}$ | 0.44 | Depleted |
| PUM **[4]** | 5325 | 54 | 653 | 481 | 0.16 | 0.71 | Neither enriched nor depleted |
| BRAT **[6]** | 4668 | 114 | 509 | 784 | 1 | 0.93 | Neither enriched nor depleted |
| RIN **[3]** | 4668 | 62 | 561 | 380 | 1 | 1 | Neither enriched nor depleted |
| AGO1 (this study) | 3400 | 196 | 340 | 551 | $1.8×10^{-16}$ | 2.4 | Enriched |
| LIG (this study) | 3382 | 197 | 338 | 500 | $9.6×10^{-21}$ | 2.7 | Enriched |

**P* values are Bonferroni-corrected for seven comparisons

**Supplementary Table S9. Overlaps between AGO1-specific, LIG-specific and AGO1-LIG co-bound mRNAs and those whose TEs increase in a PNG-dependent manner upon egg activation [12].**

| Class of genes | Total # of genes analyzed | # of shared genes | # of genes that are only PNG-dependent | # of AGO1 and/or LIG only bound genes | Fisher’s exact test *P* value* | Odds Ratio | Comment |
|---|---|---|---|---|---|---|---|
| AGO1-specific | 3385 | 99 | 437 | 298 | $2.1×10^{-6}$ | 1.9 | Enriched |
| LIG-specific | 3385 | 100 | 436 | 247 | $3.8×10^{-10}$ | 2.4 | Enriched |
| AGO1-LIG co-bound | 3385 | 97 | 439 | 253 | $1.0×10^{-8}$ | 2.3 | Enriched |
| Bound by neither AGO1 nor LIG | 3385 | 240 | 296 | 2051 | $2.2×10^{-32}$ | 0.32 | Depleted |

**P* values are Bonferroni-corrected for four comparisons
